# Phylogenetically diverse fungi harbor plant- and algal-derived plastids

**DOI:** 10.64898/2026.12.02.770904

**Authors:** Julia M. Kelliher, Aaron J. Robinson, Demosthenes P. Morales, La Verne Gallegos-Graves, Jason Gans, Leah Y.D. Johnson, Reid Longley, Buck T. Hanson, Debora F. Rodrigues, Guillaume Cailleau, Karen Davenport, Saskia Bindschedler, Pilar Junier, Gregory Bonito, Patrick S.G. Chain

**Author notes:** Corresponding authors; correspondence to &.

## Abstract

Fungi perform integral roles in the structure and function of microbial communities, and form complex and close associations with plants and algae. Interactions specifically between fungi and plant and algal chloroplasts have also been observed, with functional consequences ranging from fungal modulation of photosynthesis to the stimulation of chloroplast-derived defenses against fungal pathogen invasion. However, many of the mechanisms underpinning these interactions and the extent to which they occur remain underexplored. Herein, we present the internalization and presence of plant- and algal-derived plastids within fungal cells. Plastid 16S rRNA gene sequences were identified in hundreds of diverse fungi when screening fungal culture collections for bacterial associates. Fluorescence *in situ* hybridization imaging was used to visualize plastids in *Trichoderma* sp. and *Mortierella alpina* isolates. Chloroplast sequence enrichment probes aided in the recovery of 36-95% of complete plastomes from *Alternaria*, *Rhizopus*, and *Aspergillus* sp. isolates. Bioinformatic screens of over 75,000 publicly available fungal DNA and RNA sequencing datasets revealed 972 sequence matches with ≥2% plastome coverage to over 200 unique chloroplast references, supporting the notion that phylogenetically diverse fungi can harbor plastids derived from various plants and algae. Uptake experiments incubating a *Rhizopus* sp. isolate with extracted *Musa* sp. chloroplasts demonstrated internalization of these chloroplasts into fungal hyphae within a matter of hours. This discovery expands the concept of the endohyphal microbiome and raises a number of questions regarding how the presence of plastids in fungal cells may alter host functioning, particularly with respect to metabolism, energetics, and fitness.

## INTRODUCTION

Fungi are integral members of virtually every habitat on Earth, performing a multitude of functions, and contributing to ecosystem health and stability. A quintessential trait of many fungal species is their ability to interact with other organisms such as plants, algae, bacteria, amphibians, mammals, and insects (*1–10*). Plant-fungal interactions have been particularly well-studied due to their ubiquitous nature and the diversity of interaction types, ranging from mutualistic associations (e.g., arbuscular mycorrhizal fungi [AMF] and endophytes) to devastating antagonistic pathogens (e.g., rust phytopathogens) (*4, 11*). Mycorrhizal and endophytic relationships between plants and fungi often involve some level of interdependence and chemical exchanges that impact the functioning of each participant (*12, 13*). Fungal phytopathogens utilize multi-faceted strategies to initiate infection and overcome plant host defenses, including chloroplast-linked defensive mechanisms (*14*).

Chloroplasts are organelles known for their ability to conduct photosynthesis, however plastid organelles can perform a range of functions, including starch storage by amyloplasts and flower coloration by chromoplasts (*15*). Plastids can be directly involved in plant-fungal interactions and can contribute to critical functions in plant host defense and pathogen detection (*16–19*). Effector proteins containing chloroplast localization signals are produced by many fungal pathogens to hinder chloroplast-based defenses during infection of the plant host (*20, 21*). Chloroplasts have also been shown to accumulate at interfaces of pathogen invasion into plant tissues (*17, 22*). Additionally, fungi have been found to modulate chloroplast ultrastructure, stromule formation, transcription, metabolite accumulation, and photosynthetic activity (*23–27*). However, the mechanisms and functional implications of interactions between plant chloroplasts and fungi remain underexplored.

Beyond plants, fungi are known to interact with other photosynthetic partners, including algae and cyanobacteria, with some of the most common examples being the formation of lichens and biocrusts (*10, 28, 29*). Furthermore, the mucoromycete, *Linnemannia elongata*, has been shown to internalize entire eukaryotic microalgal (*Nannochloropsis oceanica*) cells into their hyphae (*7*). In fact, *N. oceanica* continued to live and divide within the confines of the fungal hyphae and demonstrated the ability to exchange nutrients with the fungus (*7*). Similar associations with cyanobacteria have also been observed, such as the relationship between the fungus *Geosiphon pyriformis* and *Nostoc* sp., in which the cyanobacteria remain photosynthetically active within fungal bladders (*30, 31*). Cyanobacteria have also been observed in the intracellular vacuoles of *Candida tropicalis* yeast cells, and it has even been posited that these fungi may have translucent cell walls to provide these cyanobacteria with light (*32*). These discoveries highlight the ability of fungi to harbor and exchange metabolites with diverse photosynthetic partners.

Descriptions of endohyphal associations are relatively nascent compared to descriptions of extracellular interactions between fungi and other organisms (*33–35*). Non-photosynthetic bacteria are the most widely studied members of the endohyphal microbiome, with described associations ranging from transient to obligate relationships within the fungal host (*36–40*). Associations between endohyphal bacteria and fungal hosts have primarily been described among members of the fungal phylum Mucoromycota, but are increasingly being detected throughout the fungal tree of life (*39, 41–47*). Endohyphal bacterial associations can substantially impact their fungal hosts, as exemplified by *Burkholderia*-related endobacteria, which have been shown to alter fungal host pathogenicity, toxicity, and reproduction (*48–50*). Our knowledge of endohyphal microbiota, in terms of taxonomic and functional diversity, continues to expand.

The work presented herein broadens the observed constituents of the endohyphal microbiome, and describes the ability of diverse fungi to specifically harbor plant and algal plastids. In 1975, a research group engineered *Neurospora crassa* protoplasts to internalize spinach chloroplasts, providing the first line of evidence that fungi may be capable of harboring chloroplasts in optimized conditions (*51*). The natural presence of chloroplasts in fungal cells was first speculated several decades ago when O’Connell *et al*. observed a chloroplast-like structure within *Colletotrichum lindemuthianum* hyphae that had invaded a plant host (*52*). However, no follow-on studies have been published, and there exists no further suggestions that fungi can specifically internalize or harbor plant or algal plastids. Through the combination of experimental and computational investigations, including amplicon sequencing, advanced microscopy, genomic enrichments, and bioinformatic screens of independently generated publicly available fungal sequencing data, we identified potential co-occurrences and endohyphal associations between diverse plastids and fungi. Experiments with *Rhizopus* sp. and isolated *Musa* sp. chloroplasts demonstrated the internalization of chloroplasts into fungal hyphae. Our results provide a basis for future examinations into the functional outcomes of chloroplasts in fungi. This work has extensive implications regarding the collective understanding of endosymbioses and the endohyphal microbiome, as well as fungal biology and interkingdom interactions.

## RESULTS

### Widespread presence of plastid 16S rRNA gene sequences found across multiple fungal culture collections

Phylogenetically diverse fungal isolates in culture collections originating from three continents were screened using 16S rRNA gene amplification and high-throughput sequencing to identify and classify potential bacterial associates. During this screening, sequences identical to various plant and algal chloroplast 16S rRNA gene sequences were also recovered (Table S1). Plastid 16S rRNA gene sequences were found in 154 of 294 (52.4%) of the examined isolates from four fungal phyla: Ascomycota (found in 102 out of 196 Ascomycota isolates examined), Basidiomycota (40 out of 73), Mucoromycota (11 out of 23), and Zoopagomycota (1 out of 2) (Figure 1A). Within these four phyla, 94 unique fungal genera were screened, 61 of which contained at least one isolate with plastid 16S rRNA gene sequences (Figure 1A).

**Figure 1.**
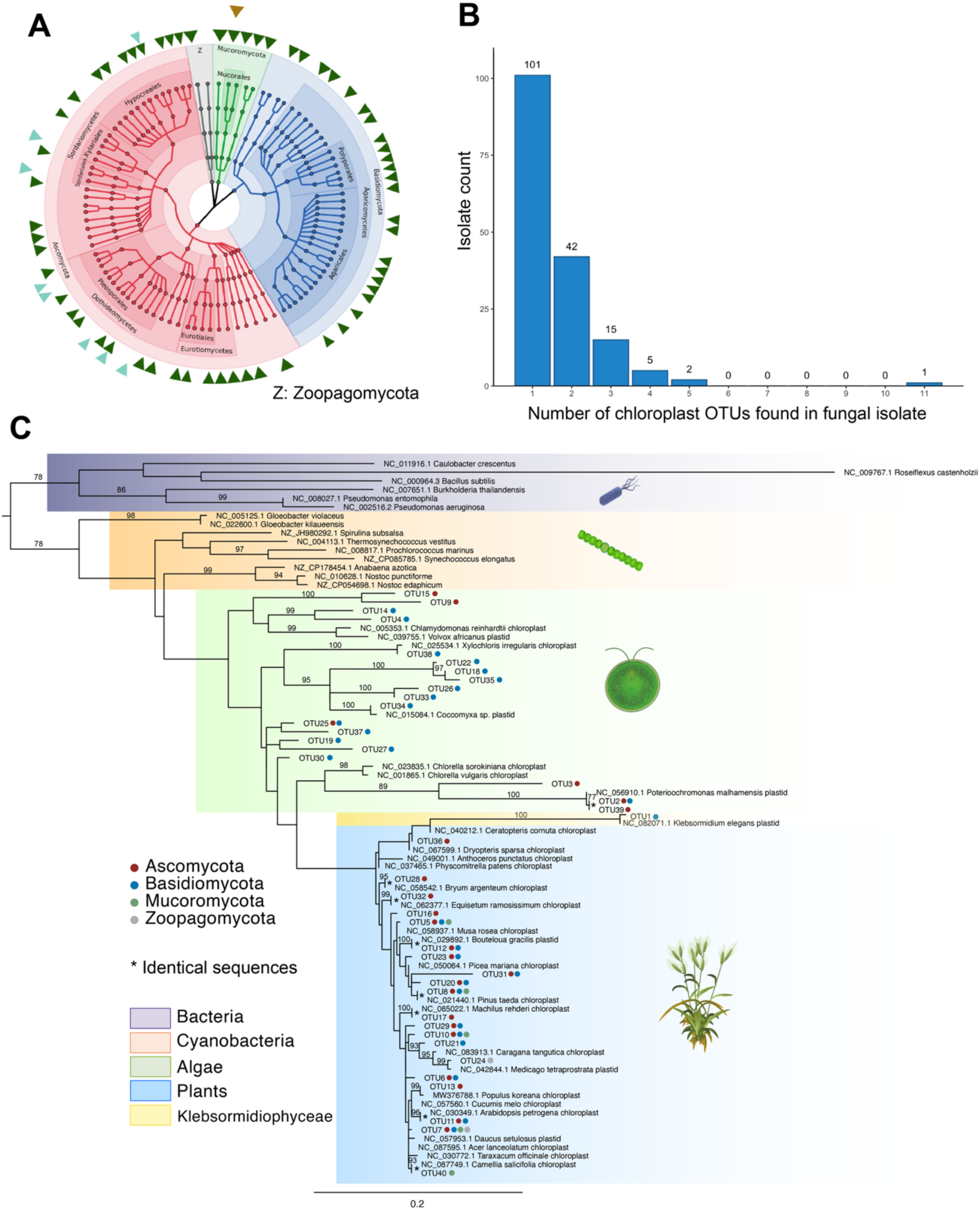
16S rRNA gene screens from multiple fungal culture collections reveal the presence of plant- and algal-derived chloroplast signatures within diverse fungi. A) Cladogram depicting the fungal taxa that were screened from the culture collections. The fungal taxa with at least one isolate that contained plastid 16S rRNA gene OTU signatures are denoted with triangles.

In total, 103 amplicon sequence variants (ASVs) were initially classified as putative plastid sequences, which were further screened, filtered (those with <95% sequence identity or <100% query coverage to plastid references were excluded; Table S2), and grouped into 38 operational taxonomic units (OTUs) based on 99% sequence similarity (Table S3; Table S4). All observed plastid 16S rRNA gene OTU representative sequences retained high similarity (>95% sequence identity) to chloroplast references within the National Center for Biotechnology Information (NCBI) nucleotide database, with 33 of the 38 OTUs having near identical (>99%) sequences. Confident taxonomic assignments at the genus level were complicated by the fact that many of the BLASTn results included multiple chloroplast reference taxa at the same sequence identity and confidence level (e.g., OTU5 had over 100 identical BLASTn results matching a range of taxa including *Musa* sp. and *Paris* sp., among others) (Table S3). In such cases, the first hit in the list was used for taxonomic assignment. This 16S rRNA gene amplicon screen, originally designed to identify bacterial associates of fungi, provides lower taxonomic resolution for plastids than for bacteria (in some cases, published plastid sequences from multiple genera, families, and orders can be identical). The identified plastids included representatives derived from diverse hosts including green algae, mosses, ferns, a diatom, as well as a number of terrestrial vascular plants (Figure 1C; Table S3). Phylogenetic analysis confirmed that plastid sequences recovered from fungal isolates were closely related to plant- and algal-derived chloroplasts, and distinct from cyanobacterial and bacterial references (Figure 1C). The aforementioned issues with phylogenetic resolution were taken into account while performing these analyses and it is important to note that the tree is informative for the purpose of confirming that the OTU representative sequences were not assigned to bacteria, including cyanobacteria, but caution should be used for inferring specific phylogenetic relationships. While 58% (89/154) of the fungal isolates contained a single plastid OTU, 27% (42/154) contained two plastid OTUs, and 15% (23/154) contained more than two unique plastid OTUs, with one *Trametes versicolor* isolate containing 11 OTUs (Figure 1B).

Plastid sequences were recovered from dozens of fungal isolates that had been maintained as stock cultures for weeks, months, or even years prior to screening, demonstrating the persistence of plastid DNA, and potentially suggesting persistence of intact plastids. Despite their potential persistence, we hypothesized that fungi recently isolated from plant-associated environments would be more likely to contain chloroplast sequences and that they would contain chloroplast signatures from their associated plant. To assess these hypotheses, fresh fungal isolates obtained from the rhizospheres of *Musa* sp. (banana) plants grown in greenhouse conditions and the endospheres of *Bouteloua gracilis*, a native grass from a local field site, were screened for plastid sequences immediately following isolation. These isolates were subjected to the same 16S rRNA gene amplicon protocol as above to assess the potential for active kleptoplasty (stealing of chloroplasts from other hosts) from their respective plant host. *B. gracilis* was selected due to the availability of local populations for sampling and the presence of grass chloroplasts in the culture collection screen. *Musa* sp. was selected due the appearance of a *Musa*-derived OTU (OTU5) across isolates representing three phyla in our culture collection. A total of 57 fungal isolates were obtained from surface-sterilized *B. gracilis* roots harvested from a New Mexico grassland site. Sixteen fungal isolates were obtained from the rhizospheres of *Musa* sp. plants. Collectively, these 73 fungal isolates represented 17 unique genera from 3 phyla (Ascomycota, Basidiomycota, Mucoromycota) (Table S5). Plastid 16S rRNA gene sequences were identified in 12 of the 73 (16%) fungal isolates obtained from the *Musa* sp. and *B. gracilis* sources (Table S6). All of the plastid amplicon sequences recovered from the *B. gracilis* endophytes corresponded to a single OTU (OTU39) identified as *Poterioochromonas malhamensis,* a golden alga known to associate with Bryophytes but not a previously described direct associate of *B. gracilis* (*53*) (Figure 1A; Table S7). Only one fungal isolate of the 16 cultured from the *Musa* rhizosphere contained a plastid OTU (OTU40), and this corresponded to *Camellia* sp. (Figure 1AC; Table S2). All 12 of the fungi with plastid sequences from this screen contained one OTU (Figure 1B). As noted, none of the observed 16S rRNA gene sequences corresponded to plastids from the plant hosts they were derived from. These experiments did not support our hypothesis and led us to further speculate that certain conditions or partners may be required for chloroplast internalization from plant hosts.

The green triangles indicate the fungi screened from the initial culture collections in which chloroplast 16S rRNA gene sequences were recovered from at least one isolate of that genus. Turquoise triangles indicate genera with isolates that contained *Poterioochromonas malhamensis* (OTU39) plastid signatures from the screen of *Bouteloua gracilis* endophytes; the brown triangle indicates the *Rhizopus* isolate that contained the *Camellia* sp. (OTU40) plastid from the screen of *Musa* sp. rhizosphere-associating fungi. B) Histogram depicting the number of OTUs found in the fungal isolates from the original culture collection screen as well as the *Musa* sp. and *B. gracilis* screens. C) Maximum likelihood tree constructed from the V3-V4 16S rRNA gene region of the plastid OTUs obtained from the culture collection fungi. Colored dots indicate which fungal phyla had representatives that contained the corresponding plastid OTU. Asterisks indicate instances of identical sequences in the alignment. The colored boxes and representative icons indicate the taxonomic assignments of the hosts of the OTUs or references, and do not necessarily represent monophyletic groups. Members of the Klebsormidiophyceae were separated and highlighted in yellow due to the NCBI Taxonomy classification as “green plant”. Bootstrap values above 70 are shown in the tree.; (OTU, operational taxonomic unit).

### Plastid presence within fungal hyphae confirmed with FISH imaging

To visually confirm plastid presence and investigate abundance and distribution within fungal hyphae, probes for RNA-based hybridization chain reaction-fluorescence *in situ* hybridization (HCR-FISH) were designed based on one of the plastid 16S rRNA gene OTUs recovered from multiple fungal isolates (OTU5, having the highest similarity to *Musa* chloroplast 16S rRNA gene sequences). The HCR-FISH probes were validated (Figure S1A) and they successfully hybridized with positive control chloroplasts extracted from *Musa* sp. leaves. No fluorescence was observed in control images obtained from a fungal isolate lacking plastid 16S rRNA gene sequences from the culture collection screen, confirming the specificity of the probes (Figure S1). Mycelia from a *Mortierella alpina* (LANL.1351.60) and a *Trichoderma* sp. isolate (LANL.1351.13) that contained OTU5 signatures were independently stained with the HCR-FISH probes and imaged with confocal microscopy (Figure 2A-C; Figure S1; Movie S1). The images confirmed the presence of the target plastid 16S rRNA gene sequences within the fungal hyphae (Figure 2; Figure S1). The size and shape of the plastid-targeted fluorescence signals detected within the fungal hyphae were comparable to those observed in the isolated chloroplast control samples (Figure S1B). No colocalization with fungal nuclei was observed, indicating that these sequences were not incorporated into the fungal nuclear genomes (Figure 2C; Figure S1E). The plastids were generally observed at a low density and abundance across examined mycelia, and not all hyphae contained plastids. The plastid fluorescence signatures within the LANL.1351.60 *Mortierella alpina* isolate were often grouped within the fungal mycelia (Figure 2BC). Furthermore, to evaluate the persistence of intact plastids within fungi under long-term storage conditions, HCR-FISH was used to detect positive signals of seemingly intact plastids within the hyphae of two fungal isolates (LANL1351.60 and LANL.1351.13) which were periodically re-grown and sampled over the course of a year from refrigerated water stocks (Figure S1D).

**Figure 2.**
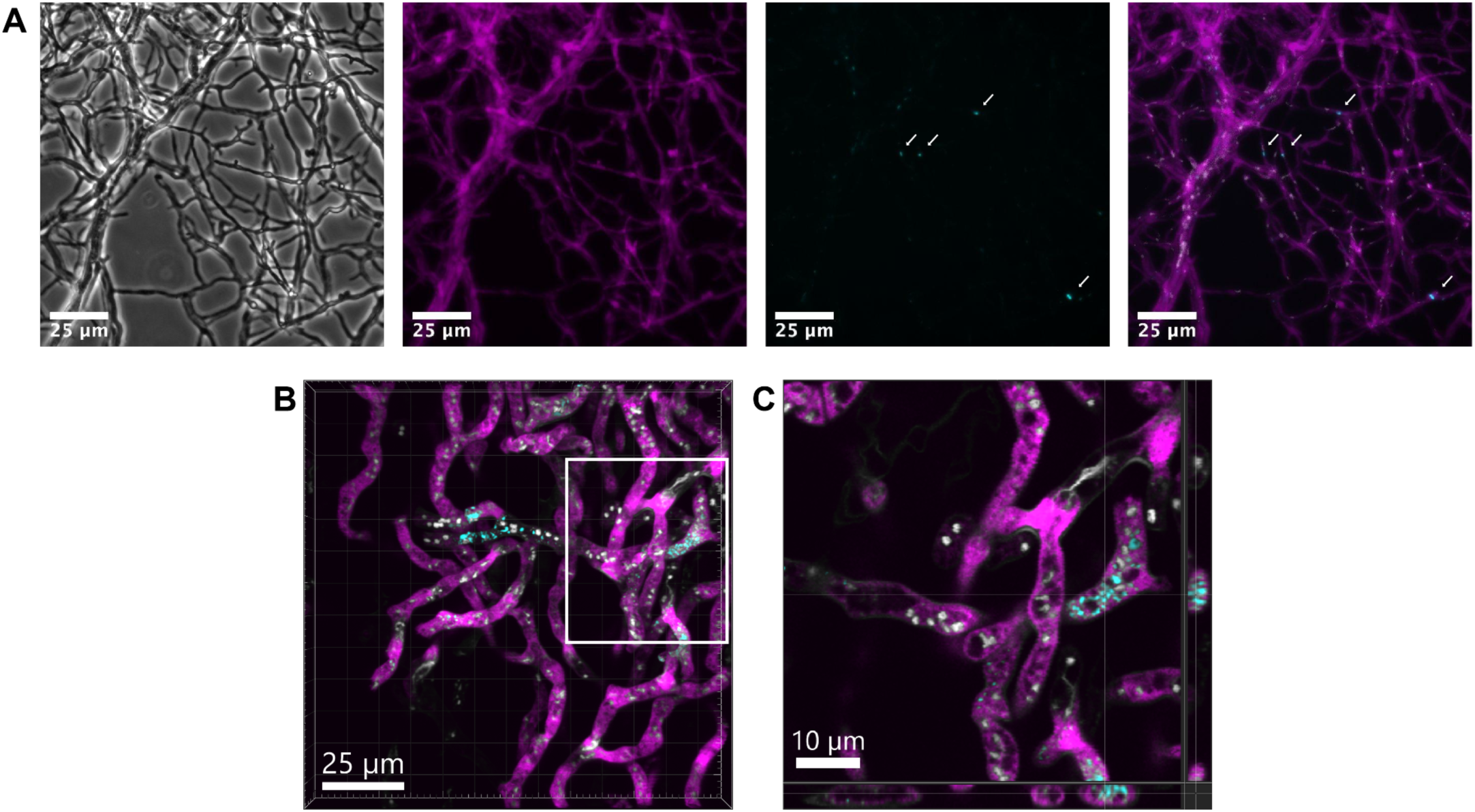
Endohyphal plastid sequences within *Mortierella alpina* (LANL.1351.60) mycelium revealed using HCR-FISH imaging. A) Fluorescence microscopy images of a *Mortierella alpina* strain. Left to right: brightfield; 18S rRNA gene FISH staining for fungal ribosomes (magenta); plastid fluorescence from 16S rRNA gene HCR-FISH staining (turquoise), four examples annotated with white arrows; overlay of the two center panels as well as fungal nuclei (DAPI staining: white) with the same four example plastids annotated with white arrows. B) Confocal image of LANL.1351.60 depicting stained plastids (turquoise) within fungal hyphae (18S: magenta). Fungal nuclei were visualized through DAPI staining (white). C) Zoomed in area from the white rectangle in panel B. Orthogonal views from the crosshairs in the confocal Z-stacks (XY plane) are shown on the right side (YZ) and bottom (XZ) of the image. (HCR-FISH, hybridization chain reaction-fluorescence *in situ* hybridization; DAPI, 4′,6-diamidino-2-phenylindole). Video projection provided as Movie S1.

### Probe-based enrichment recovers near complete plastomes

To further investigate the genomic composition of the putative chloroplasts observed in our fungal isolates beyond 16S rRNA gene sequences, and to overcome the observed low relative abundance of these plastids within fungal cultures, we designed a custom suite of 58,666 sequence enrichment probes using 4,581 genomes from the NCBI RefSeq plastid sequence database (Table S8). *Musa* sp. chloroplast DNA was serially diluted and spiked into aliquots of fungal DNA extracted from a *Mortierella alpina* isolate (LANL.1351.125) that did not contain plastid sequences based on the aforementioned 16S rRNA gene screen (Table S1). These spike-in samples, which started with a concentration of 0.057 ng/µL of *Musa* sp. chloroplast DNA were split into aliquots to test the efficiency of the enrichment probes and protocol. Unenriched and enriched libraries from these spike-in samples were sequenced (Table S9) and a regression analysis demonstrated a strong linear relationship between the number of sequenced chloroplast-specific reads and the input concentration of chloroplast DNA (Figure 3A). The spike-in experiment and analyses validated the efficacy of the probes to enrich for low concentrations of chloroplast DNA within fungal DNA extractions. The enrichment protocol was then performed using DNA extracted from three fungal isolates with previously observed chloroplast 16S rRNA gene signatures. These isolates represent three fungal genera *Alternaria* (LANL.1351.99), *Rhizopus* (BP16B), and *Aspergillus* (LANL.1351.40).

**Figure 3.**
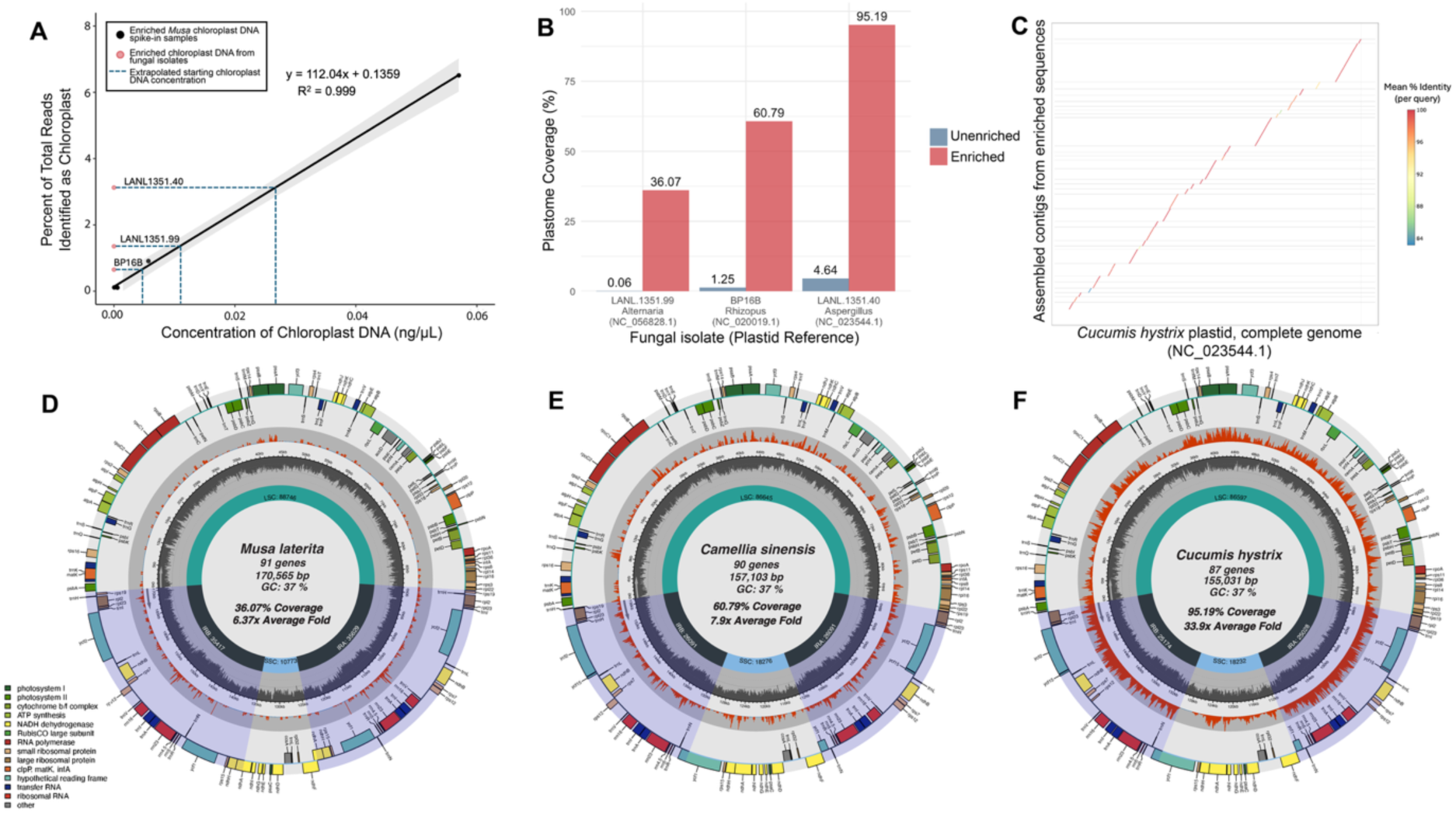
Sequence-based enrichment probes enhance recovery of plastid sequences from fungal DNA extractions. A) Results of the serial dilution spike-in enrichment experiment showing the concentration of chloroplast DNA (ng/µL) (x-axis) with the percent total reads identified as being chloroplast-derived (y-axis). The linear regression shows the results of the enriched sequencing of the spike-in experiment (black dots). The results of the three fungal sample enrichments (LANL.1351.99, BP16B, and LANL.1351.40) in terms of percent of total reads identified as chloroplast are shown with red dots, and their respective extrapolated chloroplast DNA concentrations for the enriched fungal samples are shown with the dotted blue lines. B) The impact of the enrichment protocol on plastome recovery for the three fungal isolates. Bars represent the percent plastome coverage recovered from the samples (Red bars: enriched samples; blue bars: unenriched samples). C) Comparison of genome synteny between assembled contigs generated using the enriched sequencing data from LANL.1351.40 and the *Cucumis hystrix* (NC_023544.1) reference plastome. D-F) Plastome plots with read-mapping results to the closest plastid references. GC content of the plastomes are shown as the inner gray ring, and plastome depth of coverage by position is shown as the red bars in the middle rings. Plastid genes are shown in the outer ring with the purple highlights indicating the inverted repeat regions. D) Diagram of the *Musa laterita* plastome recovered from the enriched library of the *Alternaria* sp. LANL.1351.99 isolate. Depth of coverage was capped at 100x. E) Diagram of the *Camellia ptilophylla* plastome recovered from the enriched library of the *Rhizopus* BP16B isolate. Highest depth of coverage was 64x. F) Diagram of the *Cucumis hystrix* plastome recovered from the enriched library of the *Aspergillus* LANL.1351.40 isolate. Depth of coverage was capped at 100x.

Following enrichment, the number and percent of plastid reads recovered were 100-1000x higher than without enrichment (Table S9), yet still represent only a small fraction of the raw sequencing data (≤ 3.13% of sequenced reads). With the enriched plastid data, the linear coverage of the reference plastomes improved from 0.06%, 1.25%, and 4.64% to 36.07%, 60.79%, and 95.19%, respectively (Figure 3B; Figure 3D-F; Table S9). The starting concentration of plastid DNA in each of the fungal extractions was estimated using the equation generated from the regression analysis of the *Musa* chloroplast spike-in experiment (Table S9). Plastid DNA concentrations were extrapolated to be 0.005 (*Camellia*), 0.011 (*Musa*), and 0.027 ng/μL (*Cucumis*) for each respective fungal sample, providing further evidence of their low relative abundance within the fungal host (Figure 3A). While the same DNA extractions from the 16S rRNA gene amplicon results above were able to be used for the LANL.1351.99 and BP16B isolates, the LANL.1351.40 *Aspergillus* isolate had to be re-grown from a different stock prior to DNA extraction. The enrichments of the LANL.1351.99 and BP16B isolates recovered the plastomes of the same corresponding chloroplast genera as were detected in the 16S rRNA gene screens. Interestingly, the LANL.1351.40 isolate originally harbored plastid 16S rRNA gene signatures from OTU5, yet the enrichment results show the strong presence of *Cucumis hystrix* plastid sequences. The enrichment data suggested that the samples may contain multiple plastids, however, only the top hits for each were examined further.

The increased sequencing data from the enrichments improved alignments to chloroplast references and afforded a more detailed examination of the fungal-associated plastids.

Chloroplast sequences from all three enrichments proved to be highly similar to their respective plastome reference in the NCBI database, with calculated mutation rates (number of single nucleotide polymorphisms (SNP)s/covered bases) of only 0.002 (125/61,522) (LANL.1351.99: *Alternaria*), 0.001 (111/95,500) (BP16B: *Rhizopus*), and 0.002 (236/147,567) (LANL.1351.40:

*Aspergillus*). The 34x average fold coverage of the *Cucumis hystrix* chloroplast recovered from the *Aspergillus* isolate (LANL.1351.40) was sufficient to assemble into 50 contigs that span 75% of the reference (NC_023544.1) plastome. Alignment of the contigs to the reference suggests that little to no large-scale rearrangements have occurred in the fungal-associated plastid (Figure 3C). The gaps in coverage appear to correspond to regions of the reference with lower read coverage, as expected.

### Plastid sequences recovered from publicly available fungal sequencing projects

Publicly available fungal sequencing datasets were computationally screened for the presence of plastid sequences to further assess the prevalence of the associations between fungi and plastids, and to better ascertain the breadth of these relationships by expanding the taxonomic and functional diversity of examined fungi. NCBI Sequence Read Archive (SRA) data for 75,342 (60,771 genomic and 14,571 transcriptomic) fungal sequencing runs were screened for plastid reads (Table S10; Figure 4A). Putative plastid reads were initially detected in 51% (38,754) of the screened sequencing runs, however, after further examination, we determined that additional quality control and filtering steps were necessary. Fungal sequencing projects with potential confounding factors (e.g., projects where plant tissue was likely sequenced along with the fungus based on the accessible metadata) and projects with suspicious plastome mapping (e.g., read pile-ups on low complexity regions) were identified and excluded from further analyses (Table S10). A threshold of ≥2% plastome coverage was implemented based on the recovery observed in the enrichment results (Figure 3B). This implemented threshold resulted in our “filtered” dataset consisting of 972 (705 genomic and 267 transcriptomic) fungal SRA runs (Table S10).

**Figure 4.**
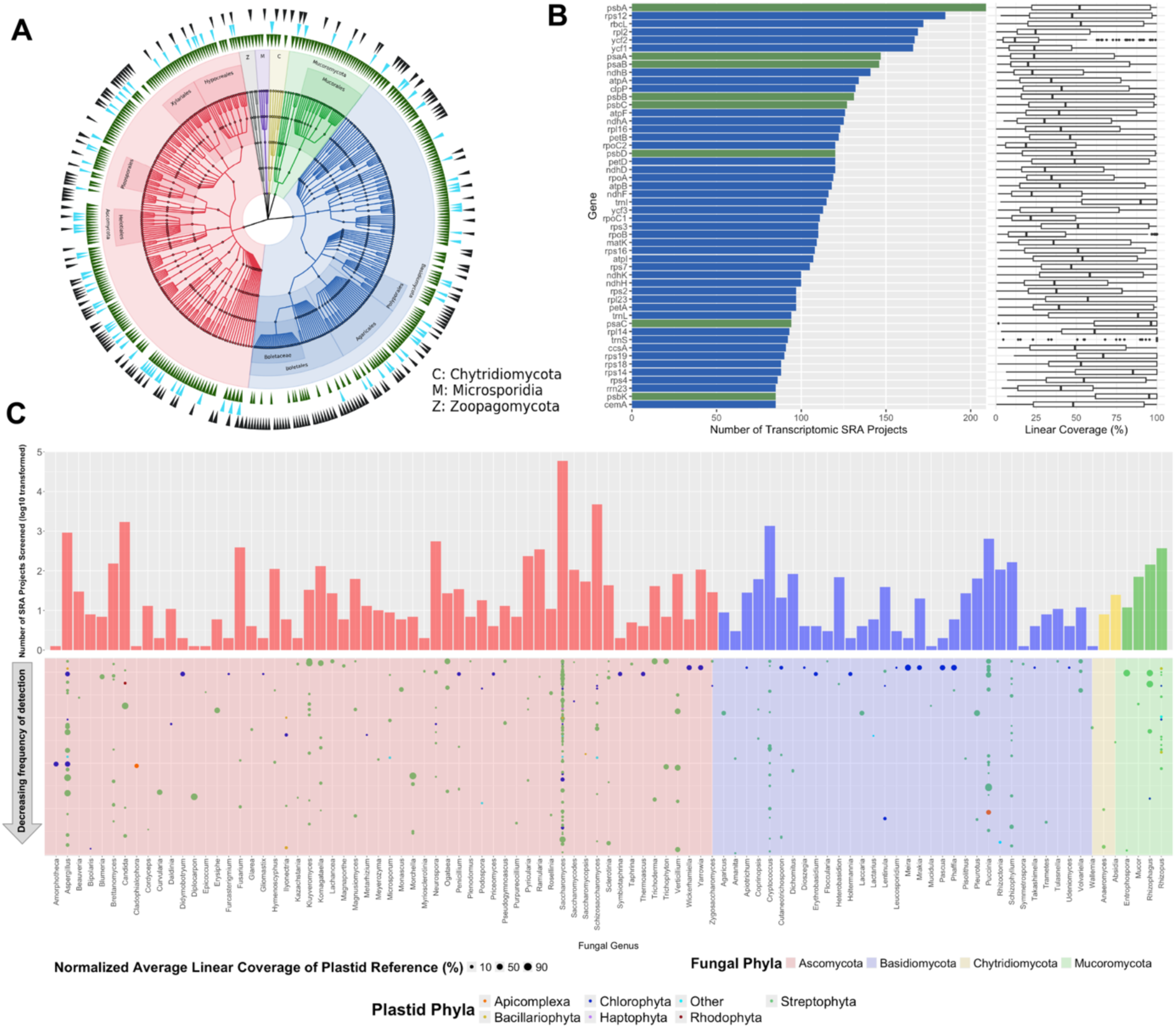
Plastid sequence detection within publicly available fungal sequencing SRA runs. A) Cladogram depicting the fungal taxonomy that was screened from the NCBI SRA (colored by fungal phyla, Ascomycota: red, Basidiomycota: blue, Mucoromycota: green, Chytridiomycota (C): yellow, Microsporidia (M): purple, Zoopagomycota (Z): gray). The green triangles denote genera where at least one SRA run had a positive chloroplast sequence hit in the unfiltered dataset. Turquoise triangles denote genera where at least one SRA run had a positive chloroplast sequence hit in the filtered dataset. Black triangles denote genera that had at least one SRA run that recovered no chloroplast reads at all. B) Top 50 genes recovered from transcriptomic fungal SRA runs (by number of runs that identified that gene); n=267 of total transcriptomic fungal SRA runs within the filtered dataset of ≥2% plastome coverage. Green denotes photosystem genes. Box plot on the right displays the linear coverage (%) of the corresponding gene for each SRA in the filtered dataset where that gene was identified. C) Top bar plot depicts the number of SRA runs screened for each fungal genus (log_10_ scale). Bottom bubble plot shows the plastids found in each fungal genus. Bubble color represents plastid host taxonomy and bubble size represents the normalized average linear coverage of the plastid reference (%) recovered from that fungal genus. Fungal genera are organized alphabetically and by fungal phyla, denoted by the background color and matched to the colors in the bar plot (Ascomycota: red, Basidiomycota: blue, Chytridiomycota: yellow, Mucoromycota: green). Bubble plot is vertically organized by most frequently recovered plastids (at the top of the bubble plot) to least frequently detected plastids (at the bottom of the bubble plot) which is denoted by the y-axis arrow.

This filtered dataset consisted of fungal sequencing runs from 4 fungal phyla, 19 classes, 36 orders, 73 families, and 98 genera representing diverse functional guilds and trophic modes (Table S10; Table S11). The top plastome hits from the NCBI plastid RefSeq organelle genome data package (excluding mitochondria) indicated the presence of 212 unique plastids from these fungal sequencing datasets (Figure 4A, Figure 4C). The putative plastid associates represented a wide taxonomic diversity of hosts spanning 7 phyla, 22 classes, 59 orders, 91 families, and 148 genera for a total of 340 unique fungal-plastid associations (Figure 4C; Figure S2A). The majority of the identified plastid-like sequences originate from land plants and green algae (270 Streptophyta associations, 49 Chlorophyta associations) while the remainder are predominantly from Rhodophyta, Bacillariophyta, Apicomplexa, and Haptophyta (Figure 4C; Figure S2A). In a few cases, putative apicoplast sequences were detected in our screen. These non-photosynthetic plastids are an essential organelle found in protozoan parasites from the phylum Apicomplexa which can infect a wide diversity of hosts, although fungal hosts have not been previously reported. One possible explanation for the detection of these sequences is that an Apicomplexan was unknowingly co-isolated with the fungus from an environmental source, as opposed to parasitizing the fungus. The three putative plastid associates identified in our enrichment experiments, *Cucumis* sp*., Musa* sp., and *Camellia* sp., were also detected in the SRA screen as potential associates of multiple fungal genera. Six other chloroplast genera were found in both the 16S rRNA gene amplicon screen and the NCBI SRA screen.

The filtered dataset revealed several fungal genera that appear to associate with chloroplasts derived from phylogenetically diverse hosts. SRA runs from members of the fungal genera *Aspergillus* (19 plastomes, 18 plastid genera), *Puccinia* (18 plastomes, 12 genera),

*Cryptococcus* (14 plastomes, 11 genera), *Rhizopus* (13 plastomes, 13 genera), and *Schizophyllum* (11 plastomes, 10 genera) exhibited high levels of plastid detection (Figure 4C). *Saccharomyces* was found to maintain the largest diversity of putative plastid associations (84 plastomes representing 64 plant genera), but *Saccharomyces* projects were also overrepresented in the screen (58,506 SRAs - 78% of all SRA runs screened) (Figure 4C). Overall, the detected plastid-like sequences appeared to be generally ubiquitous across the fungal tree of life. However, despite screening 124 SRA runs and 27 genera within the Boletaceae family, no putative plastid associates passed our quality and 2% plastome coverage cutoffs (Figure 4A). Additionally, of the 154 Microsporidia and Zoopagomycota SRA runs that were screened, no plastid associations were retained in our filtered dataset (Figure 4A).

The linear coverage of recovered plastomes was fairly limited (∼15% of the plastomes, on average) (Figure S2B). The plastome recovery (percentages) of any plastid reference found in at least five fungal sequencing datasets was visualized to examine the range of recovery (Figure S2B). In 90 SRA runs, over 50% of the complete plastome reference was recovered. Moreover, nearly complete (>90% plastome coverage) plastomes were recovered from 14 of these SRA runs (10 DNA, 4 RNA) from nine fungal genera (*Morchella, Puccinia, Saccharomyces, Entrophospora, Trichoderma, Diplocarpon, Aspergillus, Rhizophagus*, and *Candida*) across three fungal phyla (Ascomycota, Basidiomycota, and Mucoromycota). For the *Puccinia* sp. which recovered *Triticum* (wheat) chloroplast sequences, we note that this is an obligate biotroph that infects *Triticum* hosts. This project passed our metadata screen, which is reliant on descriptive metadata reported in the NCBI submission, suggesting that there may yet be some false positive associations retained in our filtered list. However, there were many instances of recovery of non-host chloroplasts throughout the entire filtered dataset, for example, a *Puccinia* project that recovered *Diphasiastrum* (clubmoss) chloroplasts. *Arabidopsis* chloroplasts were recovered from 184 runs from the filtered dataset, which should be considered with a degree of skepticism based on its widespread use as a model laboratory plant (Figure S2A).

For all 972 fungal sequencing runs in our filtered dataset, we also examined the distribution of reads mapping to the coding sequences (CDS) within each plastome (Table S10). The top 50 genes recovered from genomic (Figure S2C) and transcriptomic (Figure 4B) fungal sequencing runs were plotted with the associated linear coverage for each gene (%). These recovered coding regions included ribosomal genes (e.g., *rrn23*), photosystem genes (e.g., *psbA*), and plastid phylogenetic marker genes (e.g., *rbcL*) (Figure 4B; Figure S2C). The recovery of plastid-specific transcripts suggests that the plastids were active at the time of extraction. This SRA screen expanded upon the potential taxonomic range of fungal-plastid associations and further supported our selection of *Rhizopus* and *Musa* as a model fungus and plant chloroplast, respectively, for further examination. However, publicly available sequencing projects may contain contaminating nucleic acids or whole cells, and do not confirm internalized plastids. Further experiments were necessary to confirm the internalization of chloroplasts by fungi.

### Rhizopus internalizes isolated chloroplasts within hours

To establish if isolated chloroplasts can be internalized by fungi, we exposed a *Rhizopus* sp. isolate to a suspension of chloroplasts freshly isolated from *Musa* sp. (banana) leaves. Given the consistent recovery of chloroplast sequences from *Rhizopus* isolates from the amplicon, enrichment, and NCBI SRA screens, we selected *Rhizopus* BP13a, (isolated from *Musa* rhizosphere but having no plastid signal) for these experiments (Table S6). *Musa* chloroplasts were also found across the amplicon, enrichment, and NCBI SRA screens. *Rhizopus* cultures were grown overnight in liquid media, then extracted *Musa* sp. chloroplasts were added directly to these cultures in chamber slides. The experiments were performed in triplicate (for both “high concentration” of chloroplasts and “low concentration” of chloroplast conditions) in the dark, and the samples were periodically imaged using fluorescence microscopy (Figure 5A-D). After 30 minutes of co-inoculation, microscopy (brightfield and imaging of chloroplast autofluorescence) confirmed that many chloroplasts adhered to the surface of the fungal hyphae, and most remained attached throughout the course of the experiment (Figure 5EF). Internalization of the chloroplasts into fungal hyphae, marked by the observation of chloroplasts within the boundaries of fungal cell walls, occurred within six hours (Figure 5A-D; Figure S3; Movie S2). The chloroplasts continued to autofluorescence over the course of the 6 hour experiment (Figure 5F). Chloroplasts appeared to co-localize with several of the observed hyphal branch points and hyphal tips, suggesting a potential role of these structures in plastid internalization (Figure 5B; Figure 5C; Figure 5D; Figure S3A; Figure S3D). While several chloroplasts appeared to be within the bounds of the hyphae and or even adhered to the inside of the fungal cell wall/membrane, others appeared to be attached above or below on the outside of the hyphae within the focal plane, therefore confocal microscopy was needed to assess internalization.

**Figure 5.**
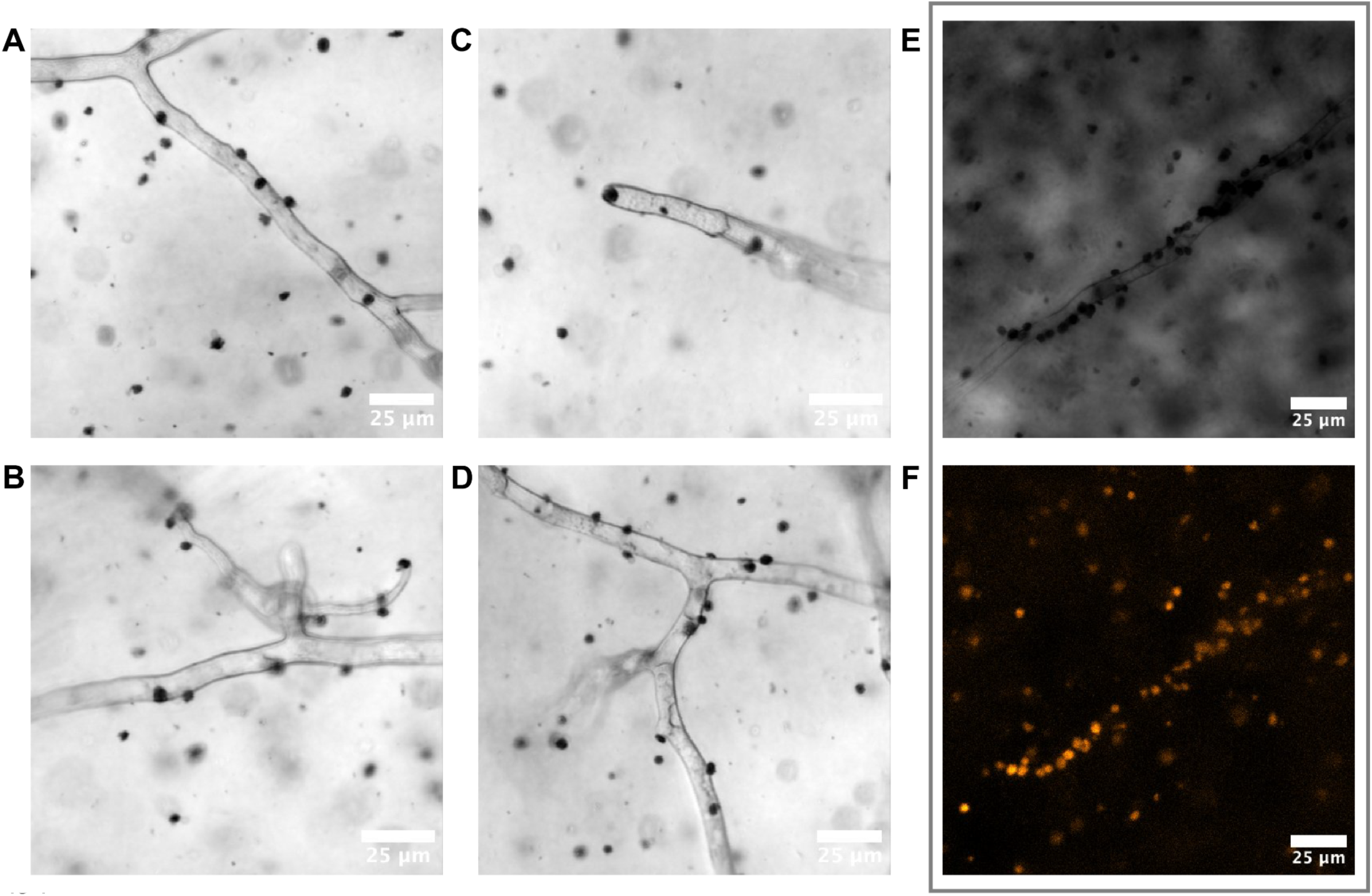
Isolated *Musa* sp. chloroplasts adhered to *Rhizopus* BP13a hyphae within 30 minutes and appeared to be internalized in several hyphae within six hours. A-D) Brightfield images depicting *Rhizopus* sp. fungal hyphae co-inoculated with isolated *Musa* sp. chloroplasts (black spheres). Several chloroplasts appeared to remain external to the hyphae, while others appeared to be internalized. Images were taken 2 hours after co-inoculation. E-F) Brightfield and associated autofluorescence images during the *Rhizopus* + *Musa* internalization experiments showing the adhesion of the chloroplasts along the outside of fungal hyphae. This pair of images was taken from the higher concentration of chloroplast inoculum (see Methods).

Following six wash steps of the fungal mycelium to remove externally-adhered chloroplasts, the samples were stained with custom-designed HCR-FISH probes and confocal microscopy was used to confirm the internalization of plastids (Figure 6A-C). Images and videos from 3D projections of this confocal data further confirm that these chloroplasts are internal and are dispersed throughout the mycelium (Figure 6BC; Movie S2).

**Figure 6.**
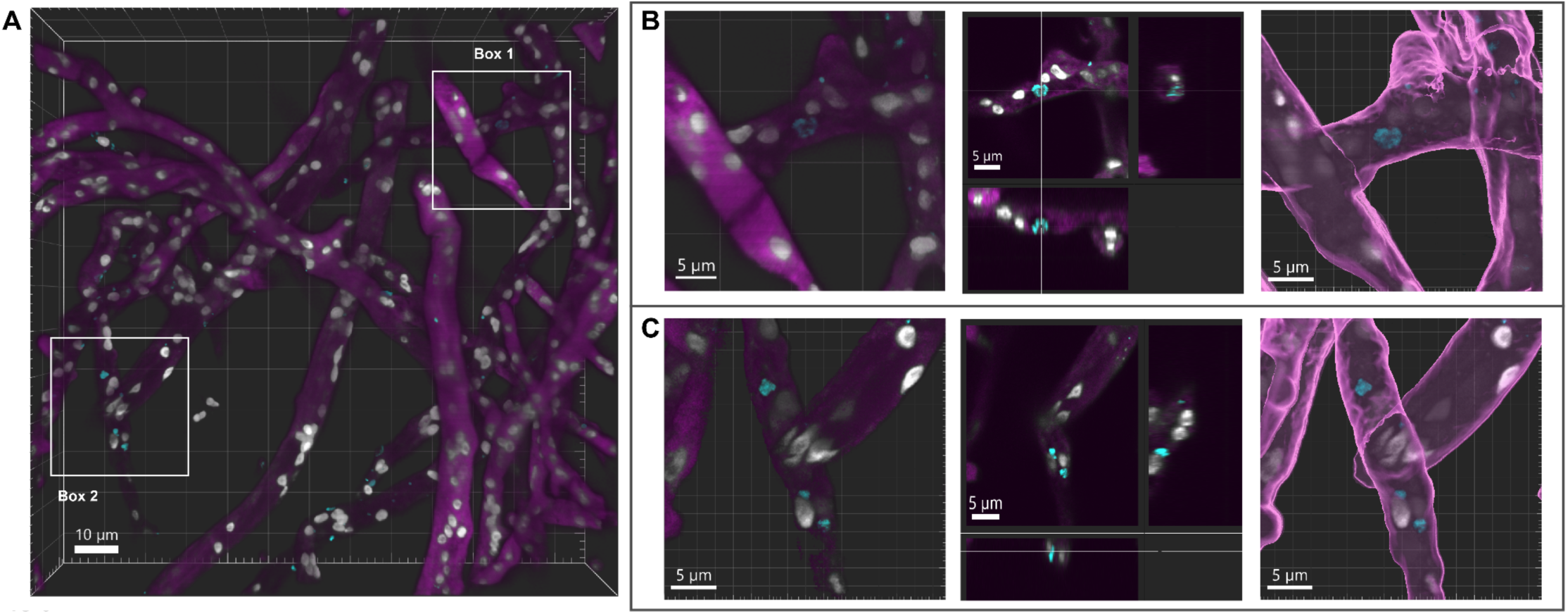
Chloroplast internalization in *Rhizopus* BP13a confirmed using confocal microscopy. A) HCR-FISH performed on *Rhizopus* BP13a provides visual evidence of endohyphal presence of internalized *Musa* chloroplasts. **Turquoise**: HCR-FISH staining of *Musa* chloroplast 16S rRNA gene; **magenta:** 18S rRNA gene FISH probe; **white**: DAPI stain of fungal nuclei. Movie S2 provides a 3D video projection of this image. B) Three visualizations of the same image from Box 1 in panel A. C) Three visualizations of the same image from Box 2 in panel A. Panels in the leftmost column for both B and C are maximum intensity Z-stack projection confocal images; images in the center column are orthogonal views of Z-stack projections including the XZ and YZ planes from the observable crosshairs; the images in the right column are 3D projections of this area of mycelia using the Imaris software. (HCR-FISH, hybridization chain reaction-fluorescence *in situ* hybridization; DAPI, 4′,6-diamidino-2-phenylindole).

## DISCUSSION

This work provides multiple independent lines of evidence suggesting that fungi are not only capable of harboring and internalizing plastids, but that this phenomenon appears to be quite widespread. Our screen of fungal cultures for bacterial signatures (*39*) led to pervasive detection of chloroplast signatures from 154 diverse fungal isolates (Figure 1). While initially disregarded as contamination, as has been done in previous studies (*54, 55*), further investigations revealed that the results were inconsistent with signatures of contamination. Detected plastid sequences matched those from a wide diversity of host plants and algae, and no chloroplast reads were recovered from our reagent, extraction, or sequencing negative controls (Table S6) (*39*). Furthermore, the culture collections were maintained and processed in four separate laboratories across three continents. None of these laboratories had handled plant or algal material prior to these results being generated. Additionally, while we recognize the caveats associated with amplification artifacts, additional results from our study demonstrated that plastids in fungi are often present at low abundances, which necessitated the use of amplification techniques for their detection. The low relative plastid abundance was also a key factor in how we approached increasing our recovery of near complete plastomes. Targeted enrichment of chloroplast sequences allowed us to obtain 36-95% coverage of plastomes from fungal DNA extractions (Figure 3).

The fungal taxa that were screened from our culture collections and from the NCBI SRA represent a wide diversity of functional and ecological guilds, beyond plant pathogens (Table S11). Some of the observed fungal-plastid pairs recovered represent known fungal-plant or fungal-algal relationships, such as the relationships between *Rhizopus* and *Camellia* plants, as well as *Rhizopus* and *Musa* (*56, 57*). However, many identified fungal-plastid pairs have not been previously described and it is unclear how some of these fungal isolates may have acquired their associated plastid. The metadata records of the fungal SRA sequencing runs were screened in a standardized manner, and runs were excluded from the filtered dataset if obvious sources of plant or algal contamination were identified. While we endeavored to ensure the quality of the filtered dataset, we also recognize the inherent limitations in reusing publicly available data without always having access to curated or accurate metadata. It is thus likely that some projects that should have been excluded might have passed our metadata screen, while other projects that should have remained in our filtered list may have been excluded (e.g., fungi originally isolated from plant material but subsequently passaged and cultured in the lab, but lacking this documentation in the metadata). Yet, the scale of the SRA screen and the diversity of both the fungi and the plastids that were found expand on the results from our culture collection screen and support the notion that plastid presence may be a widespread feature across the fungal tree of life.

Chloroplast-specific genes (e.g., photosystem genes) were recovered during analyses of enriched sequences, assembled plastomes, and from the SRA screen. In the cases where the majority of a gene was recovered, the sequences closely resembled chloroplast genome references. Additionally, comparisons of the enriched plastomes to known references showed low amounts of SNPs (0.001-0.002 SNPs/covered bases) and high levels of synteny for the assembled plastome (Figure 3C). These results imply that the recovered plastids are highly similar to plastids found within their native host plants and algae. We hypothesize that plastids within fungi are likely incapable of persisting and replicating within fungal hosts for sufficient amounts of time to allow for coevolution, as is the case with many endohyphal bacteria (*58–60*). However, additional targeted experiments are needed to address this question.

Our experiments with *Rhizopus* BP13a and *Musa* chloroplasts demonstrated that chloroplasts can adhere to fungal hyphae and become internalized in the mycelium within six hours (Figure 5; Figure 6; Movie S2). Current knowledge suggests that internalization of large cargo would require phagocytosis or other specialized forms of endocytosis, which has been observed in yeast (*61*), but was thought to not occur in filamentous fungi. However, recent research has pointed to filamentous fungi going beyond their known mechanisms of exocytosis and performing forms of endocytosis (*62–63*). The patterns observed in the internalization experiment and previous evidence of fungal internalization of microalgal cells (*7*) suggest endocytosis occurs at branch points and hyphal tips, presumably before these regions of the fungal cell wall are fully formed. These controlled experiments raise additional questions regarding plastid acquisition in natural environments. Our amplicon data from endophytes and rhizosphere fungi indicate that plastid acquisition from host roots does not always occur, and these experiments revealed unexpected recovery of plastids from other hosts (Figure 1). Roots typically contain fewer plastids, and can take the form of amyloplasts or other plastids that are responsible for functions other than photosynthesis (*64–65*). Our results also suggest that internalization in natural settings may require unique conditions or partners, or that some other form of plastid transfer may be possible (e.g., horizontal or vertical transmission). It is also possible that some plastids may be more readily internalized, or that some fungal lineages may be more receptive to internalizing external components such as plastids, as is thought to be the case with *Rhizopus* spp., which are known to harbor endobacteria and have demonstrated the ability to maintain a synthetically implanted bacterial endosymbiont (*48–49, 66*).

Our results raise a number of questions regarding potential functionality of these plastids. Adhesion to the hyphae alone may have functional consequences for the fungus, as has been demonstrated when bacteria adhere to the surface of hyphae, modulating fungal host behavior (*67*). Plastids are most commonly recognized for their role in photosynthesis, however these organelles can perform numerous cellular functions ranging from starch storage to pigment synthesis to fatty acid biosynthesis (*68–69*). They can also contribute to plant host defense and exchange effectors with invading fungal pathogens (*20–21, 70–71*). Altered chloroplast morphology or localization to different parts of the plant cell have also been observed for different fungal-plant interactions (*22, 72–74*). While our screens of transcriptome data demonstrate that several of these fungal-associating plastids are transcriptionally active, tailored studies are just now underway to ascertain the specific functional role these plastids may be performing, if any, and how they impact fungal hosts. We hypothesize that these plastids could have 1) no adaptive function and are internalized by accident, potentially in response to plastid mechanisms as a means for plastid survival, or that the plastids are being slowly digested without substantial adaptive advantages; 2) adaptive functions regarding metabolism or energy for the fungal host, where plastids may be consumed or used for their metabolites or energy stores; 3) adaptive functions furthering fungal interkingdom interactions through signaling or exchanges between the fungus and plastid host; 4) adaptive roles via neo-functionalization by the fungal host. We have not gathered results that support the fourth hypothesis and posit that this would be the least likely of the options. Many plastid functions, including maintenance and replication are thought to require host genomes and cellular support (*75–76*), and it remains unclear if and how a fungal host may be able to compensate for these requirements. We hypothesize that these plastids are unable to replicate, and instead are persisting in fungal cells similar to what has been described in other cases of kleptoplasty (*77*). Our culture collection screens indicate that plastids can indeed persist within fungi maintained under storage conditions for years, however, additional experiments are needed to evaluate the persistence and changes in plastid function over time, especially in actively growing hyphae.

While chloroplast internalization into fungal hyphae has not been previously reported, the specific internalization of functional chloroplasts by unconventional host eukaryotes is not unprecedented (*77–80*). Several single-celled eukaryotes such as dinoflagellates have demonstrated the ability to perform kleptoplasty (*81–83*). Multicellular marine flatworms were shown to harbor intracellular plastid endosymbionts taken from diatom hosts (*78*). These plastids persisted within flatworm cells and continued to photosynthesize, even in the absence of the diatom host cells and nuclei. We also note the observation of diatom plastids in our fungal culture collection and NCBI SRA screens (Figure 1: OTU3; Figure 4B). *Elysia* sp. sea slugs have demonstrated the ability to specifically ingest and maintain the chloroplasts of multiple algae over time (demonstrated for up to ten months) (*84–85*). The ingested chloroplasts continue to photosynthesize and produce lipids within the sea slug hosts and have demonstrated nutritional and developmental relevance (*86–88*). Sea slug kleptoplasty behaviors have been described as either “transient” or “permanent” which may be relevant categorizations for what we have observed in fungi (*86*). There has been conflicting evidence regarding to what extent horizontal gene transfer has occurred between the algal hosts and the sea slugs, and recent research suggests that these plastids continue to persist and function without access to algal nuclei (*84, 89*). Despite almost 50 years of experimental study, many of the mechanisms associated with sea slug maintenance of internalized chloroplasts remain enigmatic (*89–90*).

Many questions remain unanswered, and experiments to explore the mechanisms behind sensing, adhesion, internalization, persistence, and potential functional consequences of plastids within fungal cells are needed. Plastid internalization experiments that more closely mimic hosts and various natural conditions that these fungi may be exposed to will also be informative. Experiments and imaging of additional fungal isolates, particularly those with varied septation patterns, will provide further insights into how plastid density, distribution, and localization may vary across fungal hosts and conditions.

Chloroplasts have long been established as being plant and algal-specific organelles despite recent investigations suggesting acquisition and some form of maintenance in non-traditional eukaryotic hosts. This study demonstrates that phylogenetically diverse fungi are capable of harboring plant- and algal-derived plastids. While functional mechanisms and the consequences of these associations have yet to be elucidated, this discovery has broader implications for plastid and fungal biology and function, eukaryotic evolution, and interkingdom interactions. Elucidation of the molecular mechanisms governing plastid internalization and their functional consequences could have profound and far-reaching implications across bioengineering, biotechnology, agricultural, and environmental sectors.

## MATERIALS AND METHODS

### Amplification and analysis of chloroplast 16S rRNA gene amplicons from isolates in fungal culture collections

The fungal isolates from the culture collections screened for 16S rRNA gene sequences were obtained and taxonomically classified as previously described (*39*). The fungal internal transcribed spacer (ITS) sequences are available through NCBI GenBank. The unprocessed 16S amplicon sequencing data which includes the sequences identified as putative chloroplasts are available through the NCBI SRA database (BioProject accession number: PRJNA738181). Additional data and metadata for the fungal isolates and experiments can be found on Figshare: https://doi.org/10.6084/m9.figshare.c.5582283.v4. Stocks of the fungal isolates were primarily stored in water or as agar slants at room temperature or 4°C. Detailed methods for 16S rRNA gene amplicon sequencing and analysis are also described in Robinson *et al*. 2021. Briefly: a nested polymerase chain reaction (PCR) was performed on total fungal DNA extracts using 27F and 907R primers (V1-V5 region) followed by modified versions of the 341F and 806R primers (V3-V4 region). Samples were sequenced on the Illumina MiSeq platform (2×300 bp paired-end reads) along with no-template controls and controls for reagent contamination during DNA extraction and library preparation for the samples from each culture collection. Raw amplicon sequences were analyzed using QIIME2 (*91*). Taxonomic classification of denoised (DADA2) (*92*) ASVs were performed with a Naïve Bayesian Classifier trained on the V3-V4 region a custom portion of the SILVA database of 16S rRNA gene sequences (v132; clustered at 99% identity) using the SILVA reference 16S rRNA gene sequence collection (SSU 138 Ref NR 99). The 103 ASVs that were taxonomically classified as chloroplasts using the SILVA database were further assessed using BLASTn (Table S2). Any ASVs which did not align to at least one reference sequence with a 95% identity score and/or <100% query coverage were removed from subsequent analyses, leaving a total of 97 plastid ASVs (Table S2). These remaining plastid ASVs were clustered into OTUs using VSEARCH v2.22.1 with a 99% pairwise identity (--id) setting (Table S3) (*93*). This resulted in 38 OTUs. Many of the OTUs hit multiple plastid reference genera with the same percent identity, therefore the first hit in BLAST was automatically chosen after filtering by highest percent identity and lowest E value (Table S3). This then allowed for the generation of a final OTU table (Table S4). These plastid OTUs were then used in phylogenetic analyses (Figure 1C) and the design of FISH probes for imaging experiments.

### Isolation of fungi from *Bouteloua gracilis* roots & DNA extractions

Roots were harvested from *B. gracilis* plants growing at an environmental research site at the Los Alamos National Laboratory, and the roots were cut into 1 inch segments using sterilized scissors. Root segments were first washed with sterile water to remove attached soil particles and then surface-sterilized by submerging in 70% ethanol for 1 minute, rinsing with sterile water, submerging in a 1% sodium hypochlorite solution for 2 minutes, and finally several rinses with sterile water. Surface-sterilized root segments were then plated on malt extract agar (MEA) and incubated in the dark at 25°C until visible fungal growth out of the roots was observed. As fungal colonies appeared, they were excised and transferred to new MEA plates incubated at 25°C. These cultures were monitored to ensure they were visually axenic, and this was confirmed through several subsequent rounds of culturing. A small (10 mm in diameter) segment of each axenic culture obtained from the outer edge (youngest mycelia) was then transferred to a thin cellophane membrane placed over MEA. These subcultures were grown at 25°C and after several days, mycelia was harvested for DNA extraction by scraping it off the cellophane membrane. DNA was extracted using the Zymo Fungal/Bacterial Miniprep kit (Zymo Research) at the same time as the isolates from the *Musa* sp. plants (below). Negative extraction controls were included from scrapings of plates + cellophane membranes without fungal inoculum; these negative controls went on to be sequenced (Table S6).

### Isolates from rhizosphere soil of *Musa* sp. plant & DNA extractions

*Musa* roots were harvested from two *Musa* sp. plants growing in pots under greenhouse conditions. These roots were shaken and the soil surrounding the roots that fell off was taken and immediately mixed with equal parts MilliQ water and spread onto MEA plates. These plates were incubated at 25°C and when visible fungal growth was observed, these fungal isolates were transferred to new MEA plates, and subsequent transfers were performed until cultures visually appeared axenic (later confirmed with ITS amplicon sequencing, see below). Fungal isolates were transferred to MEA plates with a thin cellophane membrane to promote easier harvesting of fungal material prior to DNA extraction. These cultures were grown at 25°C for several days, then DNA was extracted from fungal isolates in the same manner as above.

**Taxonomic classification of newly obtained fungal isolates and 16S rRNA gene screening** Sanger sequences of the ITS region from the fungi isolated from *B. gracilis* roots and *Musa* rhizosphere soil were assessed for potential contamination and trimmed using the 4Peaks software (v1.8; available at: https://nucleobytes.com/4peaks/). Forward and reverse reads were merged and the resulting sequences can be found in Table S5. The ITS sequences were then taxonomically classified using BLASTn and SILVA. These DNA extractions were also utilized for the 16S rRNA gene amplicon sequencing to assess potential chloroplast associates. These samples were prepared and sequenced in a manner identical to what was done for the original culture collection isolates (described above and in Robinson *et al*., 2021). QIIME2 and DADA2 were also run in an identical manner to what was described above to generate the ASVs (Table S6).

### Phylogenetic analysis of plastid 16S rRNA sequences

The resulting OTUs from the VSEARCH results were aligned using MUSCLE (*94*). V3-V4 regions of various references were chosen from the NCBI RefSeq database or the Core Nucleotide database (accession numbers shown in the tree), and several of the cyanobacterial, plastid, and outgroup references were chosen as the same genera that were included in a publication that generated similar phylogenetic trees to assess the evolutionary placement of plastids (*95*). A maximum likelihood phylogenetic analysis was conducted using RAxML-NG with automatic model selection for DNA sequences. The GTR+FC+G4m model was selected and the analysis employed 10 randomized parsimony starting trees and 100 bootstrap replicates (*96*). Trees were visualized, labeled, and annotated using FigTree v 1.4.4 (https://github.com/rambaut/figtree/). The tree shown in Figure 1 is rooted on the bacterial outgroup.

### Chloroplast Extractions

A *Musa* sp. plant was grown in a pot under greenhouse conditions for three months prior to chloroplast extraction. Three leaves (that appeared to be healthy and green) from the top of the plant were removed with scissors. The chloroplasts from these leaves were then isolated using the Sigma Chloroplast Isolation Kit (Millipore Sigma) following the manufacturer’s instructions and with a 40/80% Percoll gradient. All chloroplast extractions were performed in the dark and tubes of isolated chloroplasts were covered with aluminum foil whenever transport between laboratory areas was necessary. Isolated chloroplasts were used as controls for the FISH staining protocol (Figure S1). For the spike-in experiment, aliquots of isolated chloroplasts were separated and DNA was extracted using the DNeasy Ultra-clean Microbial kit (Qiagen).

### FISH staining and microscopy

HCR-FISH staining was performed on fungal culture collection isolates LANL.1351.60 and LANL.1351.13 that contained OTU5 signatures. Fungal samples were grown on a malt extract agar-coated slide for 4 days. For fungal staining of plastid 16S by HCR-FISH, a ∼1 mm^2^ dissection of mycelia was made with an inoculation loop and transferred to a 0.5 mL tube and fixed for 12 hours in a solution of 4% paraformaldehyde (Thermo Fisher Scientific) in a 1X solution of RNase free phosphate buffered saline (PBS) (Thermo Fisher Scientific) at 4°C. The dissections were rinsed twice with PBS and then treated with a solution containing 0.5 mg/mL chitinase, 5 mg/mL glucanase and 1 mg/mL lysozyme in PBS for 1 hour at 37°C to digest cell wall components. Mycelia were washed three times with PBS and then treated with a stepwise buffer replacement with ethanol: PBS/50%/75%/100%/75%/50%/PBS with 3 minutes in between each step at room temperature. The PBS was then replaced with 0.1 U/uL of SUPERase•In RNase Inhibitor (20 U/uL, Thermo Fisher Scientific) in PBS for 15 minutes at room temperature. The mycelia were then preconditioned with 15% nuclease-free formamide (Thermo Fisher Scientific) in 6.5X RNase-free saline sodium citrate (SSC, Thermo Fisher Scientific). A nucleic acid probe targeting the plastid sequence was designed from the 16S rRNA gene sequence of one of the most frequently recovered chloroplasts (OTU5) from the culture collections and subjected to an NCBI BLASTn query to assess potential cross-matching with bacteria. The sequence was determined to be chloroplast-specific, unlikely to cross-hybridize with bacteria, yet would work for multiple chloroplast host plants. This was performed through a BLASTn query of the probe sequence against the NCBI standard database which returned hundreds of 100% query coverage with 100% identity matches to chloroplast sequences. A BLASTn query of the probe against NCBI fungal sequences to evaluate potential off-targets within the fungal host, found no hits at 100% query coverage with 100% identity (best hit was 82% query coverage). A BLASTn query specifically against bacterial sequences returned only ∼5 bacterial reference hits at 100% query coverage and 100% identity including several unnamed “bacterial species” entries. We compared the list of top bacterial hits with an E value <10 to the 16S rRNA gene amplicon data that we had generated when assessing bacterial associates of the fungi that were chosen for FISH imaging. We confirmed that these bacteria with the highest probability for off-targeting were not present in the 16S data we had obtained for those fungal isolates. The HCR initiator probe was designed according to the details outlined by Choi et al.. using initiator I2 for performing HCR using the DNA hairpin amplifier set B4 (H1 and H2) (*97*). The specific probe sequences are as follows: **HCR initiator probe:** CACATTTACAGACCTCAACCTACCTCCAACTCTCAC; **Chloroplast probe:** CAGATACCGTCATTGTTTCTTCATT; **H1 -**GAAGCGAATATGGTGAGAGTTGGAGGTAGGTTGAGGCACATTTACAGACCTCAACCTACCTCCAACTCTCAC - **PEG9 Spacer** - Alexa Fluor 647**; H2 - Alexa Fluor 647 - PEG18 Spacer -**CCTCAACCTACCTCCAACTCTCACCATATTCGCTTCGTGAGAGTTGGAGGTAGGTTGAGGTCTGTAAATGTG. The probe was purchased (Integrated DNA Technologies [IDT]) with a sequence extension responsible for initiating the hybridization chain reaction. (5’-CAGATACCGTCATTGTTTCTTCATTTCACATTTACAGACCTCAACCTACCTCCAACTCTCAC-3’). Additionally, a sequence for targeting eukaryotic 18S rRNA (EUK516), Cy3 - 5’-ACCAGACTTGCCCTCC -3’, was also purchased (IDT) (*98*). For preparing the hybridization solution, 125 nM of hybridization probe (each) were added to a 6.5X SSC + 15% formamide solution containing the following: 0.1 mg/mL UltraPure Salmon Sperm DNA Solution (10 mg/mL, Thermo Fisher Scientific), 0.5 mg/mL UltraPure BSA (50 mg/mL, Thermo Fisher Scientific), 20 mM ribonucleoside vanadyl complex (200 mM, New England Biolabs), and 0.1 U/uL SUPERase•In RNase Inhibitor. The mycelia were then treated with the hybridization solution overnight at 37°C.

Mycelia were then rinsed 5 times with a buffer of 5X SSC and 0.1% Tween20 (Millipore Sigma). This buffer was then replaced with Amplification Buffer (Molecular Instruments) for 30 minutes at room temperature. To perform the hybridization chain reaction, AlexaFluor 647-labeled B4-initiator targeting the hairpin probe set (Molecular Instruments) were snap-cooled as per manufacturer’s protocol. The hairpin probe set was then suspended to a final concentration of 18 pmol in 300 uL Amplification Buffer. The amplification buffer in the sample was then replaced with 50 uL of the above hairpin solution and incubated overnight at room temperature. Cultures were washed with 5X SSC three times and then treated with 1 ug/mL DAPI (Thermo Fisher Scientific) in 2X SSC for 10 minutes at room temperature. The samples were rinsed once more with 2X SSC. Mycelia were then transferred to a microscope slide and mounted with a No. 1.5 coverslip using ProLong Glass Antifade Mountant (Thermo Fisher Scientific) and cured for 48 hours before imaging. For imaging the isolated chloroplasts, centrifugations at 12,000 x g for 3 minutes were performed between steps to pellet the sample.

### Microscopy

Laser scanning confocal microscopy was performed on an Olympus FV3000 microscope equipped with lasers exciting at 405, 488, 561 and 640 nm. Filters were set for excitation of DAPI, Alexa Fluor 488, Cy3, and Alexa Fluor 647. Samples were imaged with a 1.45 NA UPLXAPO100 100X oil immersion objective lens.

Widefield microscopy images were collected using a Zeiss Axio Observer with a 0.3 NA Neofluar 10X and 0.6 NA Neofluar 40X objective lens under a phase contrast condenser. The microscope is equipped for filter sets for DAPI (335-420/383-470 nm), DsRed (538-570/562-640 nm), and Cy5 (625-665/655-715 nm).

### Image Analysis

Imaris 10.0 (Oxford Instruments) was used for volumetric visualization of imaging data. Original images were imported into Imaris for pseudocoloring and 3D reconstruction. The contrast of imaging data was adjusted identically across controls and samples from the same imaging dataset. Control samples were used to establish baseline fluorescence intensity in the image and for non-specific probe binding. Fluorescence above the baseline were determined to be features of interest. All values for gamma correction were set to one. For Figure S3E, fluorescent signatures were identified using ImageJ. To compare what appeared to be small turquoise dots in the negative control images, we measured the diameters of 35 fluorescent signatures in each condition from sets of 4 images per condition. Differences between the conditions were evaluated using the Welch’s t-test. Prior to analysis, missing values were removed. The test was two-sided and significance was defined as P<0.001. Statistical analysis was conducted in Python (3.10.13) using SciPy (1.11.4).

### In vitro HCR

For agarose gel electrophoresis, 2 uL of hairpin 1 and hairpin 2 (3 uM stock solution, Molecular Instruments) were independently heated to 95°C for 90s and cooled to 72°C for 30s and then left to cool to room temperature in the dark for 30 minutes. For samples pre-hybridized with hairpin 1 or hairpin 2, the corresponding hairpin was incubated with 2 uL of 100 nM of chloroplast probe with initiator sequence or non-specific primer sequence during heating and cooling. For *in vitro* amplification, 2 uL of 5X SSC was added to the reaction tube followed by the addition of 2 uL of the complementary hairpin. Solutions were incubated overnight for amplification at room temperature in the dark. 1X Gel Loading Dye, Purple (New England Biolabs) was added to each tube and the samples were run on a 1% agarose gel (SeaKem LE, Lonza) in 1X TBE buffer (Fisher Scientific) for 60 minutes at 120V at room temperature. The gel was stained with 1X Sybr Safe DNA Gel Stain (Thermo Fisher Scientific) for 30 minutes on a rocker at room temperature and then imaged on a GelDoc Go System (BioRad) using the Blue filter attachment. Results are shown in Figure S1A.

### Enrichment probe design & experiments

A total of 58,666 80 bp hybridization probes were computationally designed to bind to a set of 4,581 RefSeq plastid sequences (downloaded from NCBI on December 10, 2019) and 86 positive control sequences (“Sequins”)(*99*). A greedy computational algorithm was used to maximize the amount of target plastid sequences bound by each hybridization probe while simultaneously minimizing the total number of probes. To accomplish this goal, the algorithm iteratively designed probes to capture the largest amount of plastid sequence that had not already been targeted by a previously designed probe. Highly conserved plastid subsequences were identified by first counting the number of occurrences of all overlapping 32 bp subsequences (“k-mers”) present in any of the plastid sequences. Starting from the single most abundant 32 bp subsequence, all possible, contiguous 80 bp regions of plastid sequences that contained this most-abundant subsequence were ranked by the sum of the abundances of their constituent 32 bp subsequences. Regions that were predicted to bind to previously designed probes (i.e., heterodimers) or to themselves (i.e., homodimers) with a predicted nearest neighbor melting temperature greater than 50°C were excluded from further consideration. Regions were not allowed to have overlap with a region of plastid sequence that was previously selected for a probe design. Of the remaining regions, the single region with the highest abundance score was added to the output list of plastid capture probes. The abundances associated with all of the constituent 32 bp subsequences of the selected probe were set to zero to allow the next probe design iteration to select a distinct, highly conserved probe. The iterative probe design process halts after either (a) the desired number of probes have been identified, or (b) an additional probe that satisfies the dimer formation and overlap design constraints cannot be found. A limited set of Cyanobacteria sequences were used during the design process to bias the assay design away from sequences that are shared between the plastids and Cyanobacteria. The specificity of each primer pair was then tested by using the Primer Blast web tool from NCBI (and assays that have potential cross-reactivity to Cyanobacteria were discarded). The probe design algorithm has been implemented in the “Baitshop” software package using C++ and MPI and runs on Linux compute clusters. Probe designs are available in Table S8. Probes were ordered from Arbor Biosciences.

Plastid probe-enrichment experiments were performed on DNA extracts of four fungal isolates. The same DNA extractions used for the 16S rRNA gene amplicon sequencing for LANL.1351.99 (*Alternaria*) and BP16B (*Rhizopus*) were used for the enrichment experiments. The DNA was previously extracted using the MP Bio Fast DNA spin kit for soil (MP Bio). Due to insufficient remaining DNA, agar plugs of LANL.1351.40 (*Aspergillus*) from a different water stock (stored at 4°C) were grown on malt extract agar for 4 days. DNA was then extracted using the Zymo Fungal/Bacterial Miniprep Kit (Zymo Research). In parallel, a standard curve composed of decreasing *Musa* chloroplast DNA (diluted from full strength [0.57 ng/µL] at, 1:10, 1:100, and 1:1000 increments) was added to a fungal DNA extract that showed no previously detected chloroplast signal (LANL.1351.125; *Mortierella alpina*; [41.5 ng/µL]). The concentration of DNA was obtained using the Qubit DNA Assay Kit (ThermoFisher Scientific, Cat. # Q32854). The quality of the DNA was determined by running the sample on an E-Gel 1% agarose gel (ThermoFisher, Cat# G402001) with Lambda DNA/HindIII Marker (ThermoFisherScientific, Cat. #FER SM0103).

These *Musa* spike-in samples were split into two aliquots, with one aliquot at each concentration undergoing the enrichment protocol (see below) prior to sequencing (enriched) and the other being sequenced directly (unenriched) (Table S9).

Prior to enrichment experiments, fungal DNA pools and Musa spike-ins were subjected to standard protocols for library preparation using the NEBNext Ultra II library preparation kit (New England Biolabs, Cat. #E7645L) for Illumina 1 ng of DNA was fragmented using a Covaris E220, and adapters and indexes were added onto the ends of the fragments. Illumina libraries were eluted in DNA Elution Buffer (Zymo Research, Cat. #D3004-4-10). The library concentrations were obtained using the Qubit dsDNA HS Assay (ThermoFisher Scientific, Cat. #Q32854). The average size of each library was determined by the Agilent BioAnalyzer High Sensitivity DNA Kit (Agilent, Cat. #5067-4626). Accurate library quantifications were determined using the Library Quantification Kit – Illumina/Universal Kit (KAPA Biosystems, KK4824). Libraries were normalized to the same concentration based on the qPCR results.

For the enriched samples, 250ng of each library were incubated with the enrichment probes prior to sequencing according to the manufacturer’s instructions (Arbor Biosciences). Each of the enriched and unenriched libraries were sequenced on the Illumina NextSeq 500 generating paired-end 151 bp reads using approximately 0.195% of the NextSeq 500 High Output Kit v2.5 (Illumina, Cat. #20024908).

Quality filtered reads obtained using the EDGE bioinformatics platform (*100*) (https://edge.readthedocs.io/en/latest/gui.html#pre-processing) from enriched and unenriched sequencing libraries were first mapped against the entire NCBI organelle dataset (mitochondrial sequences excluded) using Minimap2 (*101–102*) (--secondary=no -ax sr) to identify the most closely related plastome reference based on percent linear coverage. Following reference selection, reads from each experiment were mapped to the selected plastome reference using Minimap2 (--secondary=no -ax sr). Samtools and BBtools were used to generate mapping statistics and compare between enriched and unenriched sequencing libraries. Variant calling was performed using the BCFtools mpileup utility (https://github.com/samtools/bcftools).

Quality filtered reads from the enriched sequencing library obtained from the LANL.1351.40 *Aspergillus* isolate were de-novo assembled using GetOrganelle v1.7.5 (https://github.com/Kinggerm/GetOrganelle) (*103*). Scaffolds from this assembly were aligned to the *Cucumis hystrix* (NC_023544.1) plastome reference using nucmer and the synteny analysis (Figure 3C) was visualized using R and the Plotly JavaScript open source graphing library.

### SRA screen

SRA runs selected for screening were obtained from the list of runs in the NCBI database associated with the ‘fungi’ taxonomic identifier (NCBI:txid4751). A total of 75,342 fungal SRA runs sequenced on Illumina platforms and with either ‘GENOMIC’ or ‘TRANSCRIPTOMIC’ designations were downloaded using the SRA Toolkit (https://github.com/ncbi/sra-tools) and screened for the presence of chloroplast sequences. Reads from each SRA file were aligned to references from the NCBI organelle sequence dataset (excluding mitochondrial sequences) (https://www.ncbi.nlm.nih.gov/datasets/organelle/) using Minimap2 (-ax sr) ( https://github.com/lh3/minimap2). Quality issues with several plastid references in the NCBI database were previously published by our team (*104*), and these low-quality references were excluded along with several additional references with newly identified problems that impacted accurate detection of chloroplast sequences. The identification of all problematic plastome references in the NCBI database was outside the scope of this work. However, a list of excluded references and the justifications for their exclusion are provided in the supplementary material. The pileup.sh script from the BBtools package (https://sourceforge.net/projects/bbmap/) was used to generate mapping statistics, and the plastome reference with the highest linear coverage was selected as the representative reference for each SRA run. It was common for reads to map to more than a single plastome reference using this approach. A minimum threshold of 500 basepairs of linear coverage was applied and SRA runs which did not have a single plastome reference with at least 500 bp linear coverage were marked as not having any plastid sequences present. Metadata for each SRA run was retrieved using the Entrez Direct E-utilities esearch and efetch commands. To assess the linear coverage of coding (CDS) regions, the accompanying GFF file for each representative plastome reference was downloaded from NCBI and the gene coordinates from this file were cross-referenced against the positional mapping output provided by Minimap2.

The metadata for SRA runs with identified plastome sequences were then screened for evidence that the sequencing data may contain or be contaminated with plant or algal DNA. Due to the inconsistent nature of publicly available metadata, we performed this metadata screen to the best of our ability in a standardized fashion. However, some runs that were contaminated with plant or algal DNA may still be present in the filtered dataset. Only metadata immediately available through the NCBI Study links were considered (e.g., reported a host plant without strong evidence of subculturing). Any SRA run with questionable metadata suggesting a strong likelihood of plant or algal contamination (e.g., extraction conducted on a leaf or other plant tissue) was excluded from the filtered dataset. A list of SRA accessions filtered due to metadata can be found in supplementary material. Following the metadata screen, an additional round of filtering was performed to only include SRA runs in which ≥ 2% of the plastome reference was recovered. This threshold was selected due to the results of our enrichment experiments where the unenriched fungal samples were recovering between 0.06-4.64% of their plastome references. Additionally, it was found that applying this threshold excluded SRA runs containing reads which only mapped to low-complexity and other problematic regions in plastome references, increasing confidence in the results. A summary of the mapping results can be found in the supplementary material, including information on which runs were filtered due to metadata and plastome coverage.

### Internalization Experiment

Seven cultures of *Rhizopus* isolate BP13a were grown overnight at 25°C in potato dextrose broth in chamber slides. Three were designated as “low chloroplast concentration”, three were designated as “high chloroplast concentration”, and one was left as a “no chloroplast control”. The morning of the internalization experiment, chloroplasts were isolated from three freshly removed *Musa* sp. leaves using the Sigma Chloroplast Isolation Kit (Millipore Sigma) according to the manufacturer’s instructions (see above). 50µl of extracted chloroplasts was added directly to the “high concentration” samples, whereas another aliquot of extracted chloroplasts was subjected to a 1:10 dilution prior to adding 50µl into the three “low concentration” samples that contained the growing *Rhizopus* cultures. A separate chloroplast-only control was also included. The co-inoculated samples were then continuously monitored and imaged every 30 minutes via fluorescence microscopy over the course of six hours. After the six hours, the samples were subjected to the wash steps, fixation steps, and FISH staining protocol as described above. For this experiment, the samples were subjected to additional rounds of wash steps (three extra wash steps) to decrease recovery of extracellular chloroplasts. The FISH stained samples were then imaged using confocal microscopy and the 3D projection images were generated in the same manner as described above.

### FunGuild Data

The fungal genera from the SRA screen were run through FunGuild (*105*) Guilds_v1.1 (https://github.com/UMNFuN/FUNGuild) and the results were directly copied into Table S11.

### Figure generation

Cladograms of fungal taxa (Figure 1A; Figure 4A) were created using the GraPhlAn (https://github.com/biobakery/graphlan) software tool. Taxonomic information used to generate these plots were acquired using the NCBI taxonomy identifiers (taxids) for each fungal genus. For cases where taxonomic synonyms existed, the representative name in the NCBI taxonomy database was used. The histogram shown in Figure 1B was created using ggplot2 (*106–107*) in Rstudio (*108*). The plastome plots (Figure 3D, E and F) were generated using Chloroplot (https://irscope.shinyapps.io/Chloroplot/). Samtools was used to extract the average fold coverage of each base in the selected plastome reference following mapping with Minimap2, and a cap of 100x fold coverage per base was applied to all three plots. Mapping statistics were generated using BBtools. The Sankey plot (Figure 5A) was generated using the filtered SRA screen dataset (≥ 2% plastome coverage) as the input, which was formatted for import into the SankeyMATIC software (https://sankeymatic.com/ https://github.com/nowthis/sankeymatic ).

Sankey parameters and settings: 0px vertical space between nodes; 50px node width; “Use the Target Node’s Color” for flow colors; flow opacity: 1.0; flow cross-check: on; node opacity: 1.0. Figure 3C was generated from alignments created using the nucmer utility from the MUMmer software package (https://github.com/mummer4/mummer) and visualized using R and the Plotly JavaScript open source graphing library (https://plotly.com/javascript/).

## Acknowledgements

We would like to thank Cheryl Gleasner for performing library preparation and sequencing, Simone Lupini and Hang Nguyen for their preparations of fungal isolates at the University of Houston, the teams at the University of Neuchâtel and at the University of São Paulo for access to their fungal culture collections, Geoffrey House for his work on the preliminary results of this project, and Bjoern Hamberger for his careful reading of the manuscript and insights into chloroplast functioning. LA-UR-25-28595.

## Author contributions

Conceptualization: JMK, AJR, DPM, JG, DFR, GC, KD, SB, PJ, GB, PSGC

Methodology: JMK, AJR, DPM, LVGG, JG, LYDJ, BH, DFR, GC, KD, SB, PJ, GB, PSGC

Investigation: JMK, AJR, DPM, LVGG, JG, RL, BH, DFR, GC, SB, PJ, GB, PSGC

Visualization: JMK, AJR, DPM, GC, PJ, GB, PSGC

Supervision: KD, PJ, GB, PSGC

Funding acquisition: PSGC

Resources: DPM, JG, DFR, SB, PJ, GB, PSGC

Writing—original draft: JMK, AJR, DPM, JG, LYDJ, RL, BH, DFR, GC, KD, SB, PJ, GB, PSGC

Writing—review & editing: JMK, AJR, DPM, JG, LYDJ, RL, BH, DFR, GC, KD, SB, PJ, GB, PSGC

## Data, code, and materials availability

The fungal ITS and associated 16S rRNA gene data from the culture collection screens was already made publicly available through NCBI (BioProject accession number: PRJNA738181). The additional fungal ITS, associated 16S rRNA gene screening data, and the data from the enrichment experiments (including the raw sequencing files) are all available through NCBI (BioProject accession number: PRJNA1306674).

## Supplementary Materials

- **Supplementary Materials PDF file includes:**

`o` Figs. S1 to S3
`o` Table S9
- **Other Supplementary Materials for this manuscript include the following:**

`o` Movies S1 to S2
`o` Table S1 to S11 (other than S9)

## REFERENCES

1. Hajek, A.E., and Leger, R.J.S., Interactions Between Fungal Pathogens and Insect Hosts. Annual Review of Entomology 39, 293–322 (1994). 10.1146/annurev.en.39.010194.001453.

2. Mueller, U.G., and Gerardo, N., Fungus-farming insects: Multiple origins and diverse evolutionary histories. Proceedings of the National Academy of Sciences 99, 15247–15249 (2002). 10.1073/pnas.242594799.

3. Rodriguez, R.J., White Jr, J.F., Arnold, A.E., and Redman, R.S., Fungal endophytes: diversity and functional roles. New Phytologist 182, 314–330 (2009). 10.1111/j.1469-8137.2009.02773.x.

4. Bonfante, P., and Genre, A., Mechanisms underlying beneficial plant–fungus interactions in mycorrhizal symbiosis. Nat Commun 1, 48 (2010). 10.1038/ncomms1046.

5. Van Rooij, P., Martel, A., Haesebrouck, F., and Pasmans, F., Amphibian chytridiomycosis: a review with focus on fungus-host interactions. Vet Res 46, 137 (2015). 10.1186/s13567-015-0266-0.

6. Deveau, A., Bonito, G., Uehling, J., Paoletti, M., Becker, M., Bindschedler, S., Hacquard, S., Hervé, V., Labbé, J., Lastovetsky, O.A., Mieszkin, S., Millet, L., Vajna, B., Junier, P., Bonfante, P., Krom, B., Olsson, S., van Elsas, J.D., Wick, L.Y., Bacterial-fungal interactions: ecology, mechanisms and challenges. FEMS Microbiol Rev 42, 335–352 (2018). 10.1093/femsre/fuy008.

7. Du, Z.-Y., Zienkiewicz, K., Vande Pol, N., Ostrom, N.E., Benning, C., and Bonito, G.M., Algal-fungal symbiosis leads to photosynthetic mycelium. eLife 8, e47815 (2019). 10.7554/eLife.47815.

8. Bahram, M., and Netherway, T., Fungi as mediators linking organisms and ecosystems. FEMS Microbiology Reviews 46, fuab058 (2022). 10.1093/femsre/fuab058.

9. Elliott, T.F., Truong, C., Jackson, S.M., Zúñiga, C.L., Trappe, J.M., and Vernes, K., Mammalian Mycophagy: a Global Review of Ecosystem Interactions Between Mammals and Fungi. Fungal Systematics and Evolution 9, 99–159 (2022). 10.3114/fuse.2022.09.07.

10. Bonito, G., Ecology and evolution of algal–fungal symbioses. Current Opinion in Microbiology 79, 102452 (2024). 10.1016/j.mib.2024.102452.

11. Zeilinger, S., Gupta, V.K., Dahms, T.E.S., Silva, R.N., Singh, H.B., Upadhyay, R.S., Gomes, E.V., Tsui, C.K.-M., and Nayak S, C. Friends or foes? Emerging insights from fungal interactions with plants. FEMS Microbiology Reviews 40, 182–207 (2016). 10.1093/femsre/fuv045.

12. Brundrett, M.C., Coevolution of roots and mycorrhizas of land plants. New Phytologist 154, 275–304 (2002). 10.1046/j.1469-8137.2002.00397.x.

13. Corradi, N., and Bonfante, P., The Arbuscular Mycorrhizal Symbiosis: Origin and Evolution of a Beneficial Plant Infection. PLoS Pathogens 8 (2012). 10.1371/journal.ppat.1002600.

14. Doehlemann, G., Ökmen, B., Zhu, W., and Sharon, A., Plant Pathogenic Fungi. In The Fungal Kingdom (John Wiley & Sons, Ltd), pp. 701–726 (2017). 10.1128/9781555819583.ch34.

15. Wise, R.R. The Diversity of Plastid Form and Function. In The Structure and Function of Plastids, R. R. Wise and J. K. Hoober, eds. (Springer Netherlands), pp. 3–26 (2006). 10.1007/978-1-4020-4061-0_1.

16. Kretschmer, M., Croll, D., and Kronstad, J.W., Chloroplast-associated metabolic functions influence the susceptibility of maize to Ustilago maydis. Molecular Plant Pathology 18, 1210–1221 (2017). 10.1111/mpp.12485.

17. Irieda, H., and Takano, Y., Epidermal chloroplasts are defense-related motile organelles equipped with plant immune components. Nat Commun 12, 2739 (2021). 10.1038/s41467-021-22977-5.

18. Gao, C., Xu, H., Huang, J., Sun, B., Zhang, F., Savage, Z., Duggan, C., Yan, T., Wu, C., Wang, Y., and Vleeshouwers, V.G., Kamoun, S., Bozkurt, T., Dong, S., Pathogen manipulation of chloroplast function triggers a light-dependent immune recognition. Proceedings of the National Academy of Sciences 117, 9613–9620 (2020). 10.1073/pnas.2002759117.

19. Littlejohn, G.R., Breen, S., Smirnoff, N., and Grant, M., Chloroplast immunity illuminated. New Phytologist 229, 3088–3107 (2021). 10.1111/nph.17076.

20. Petre, B., Lorrain, C., Saunders, D.G.O., Win, J., Sklenar, J., Duplessis, S., and Kamoun, S., Rust fungal effectors mimic host transit peptides to translocate into chloroplasts. Cellular Microbiology 18, 453–465 (2016). 10.1111/cmi.12530.

21. Xu, Q., Tang, C., Wang, X., Sun, S., Zhao, J., Kang, Z., and Wang, X., An effector protein of the wheat stripe rust fungus targets chloroplasts and suppresses chloroplast function. Nat Commun 10, 5571 (2019). 10.1038/s41467-019-13487-6.

22. Savage, Z., Duggan, C., Toufexi, A., Pandey, P., Liang, Y., Segretin, M.E., Yuen, L.H., Gaboriau, D.C.A., Leary, A.Y., Tumtas, Y., Khandare, V., Ward, A., Botchway, S., Bateman, B., Pan, I., Schattat, M., Sparkes, I., Bozkurt, T., Chloroplasts alter their morphology and accumulate at the pathogen interface during infection by Phytophthora infestans. The Plant Journal 107, 1771–1787 (2021). 10.1111/tpj.15416.

23. Caplan, J.L., Kumar, A.S., Park, E., Padmanabhan, M.S., Hoban, K., Modla, S., Czymmek, K., and Dinesh-Kumar, S.P., Chloroplast Stromules Function during Innate Immunity. Developmental Cell 34, 45–57 (2015). 10.1016/j.devcel.2015.05.011.

24. Ghosh, S., Kanwar, P., and Jha, G., Alterations in rice chloroplast integrity, photosynthesis and metabolome associated with pathogenesis of Rhizoctonia solani. Sci Rep 7, 41610 (2017). 10.1038/srep41610.

25. Rozpądek, P., Wężowicz, K., Nosek, M., Ważny, R., Tokarz, K., Lembicz, M., Miszalski, Z., and Turnau, K., The fungal endophyte Epichloë typhina improves photosynthesis efficiency of its host orchard grass (Dactylis glomerata). Planta 242, 1025–1035 (2015). 10.1007/s00425-015-2337-x.

26. Rozpądek, P., Nosek, M., Domka, A., Ważny, R., Jędrzejczyk, R., Tokarz, K., Pilarska, M., Niewiadomska, E., and Turnau, K., Acclimation of the photosynthetic apparatus and alterations in sugar metabolism in response to inoculation with endophytic fungi. Plant, Cell & Environment 42, 1408–1423 (2019). 10.1111/pce.13485.

27. Macías-Rubalcava, M.L., García-Méndez, M.C., King-Díaz, B., and Macías-Ruvalcaba, N.A., Effect of phytotoxic secondary metabolites and semisynthetic compounds from endophytic fungus Xylaria feejeensis strain SM3e-1b on spinach chloroplast photosynthesis. Journal of Photochemistry and Photobiology B: Biology 166, 35–43 (2017). 10.1016/j.jphotobiol.2016.11.002.

28. Grimm, M., Grube, M., Schiefelbein, U., Zühlke, D., Bernhardt, J., and Riedel, K., The Lichens’ Microbiota, Still a Mystery? Front. Microbiol. 12 (2021). 10.3389/fmicb.2021.623839.

29. Weber, B., Belnap, J., Büdel, B., Antoninka, A.J., Barger, N.N., Chaudhary, V.B., Darrouzet-Nardi, A., Eldridge, D.J., Faist, A.M., Ferrenberg, S., Havrilla, C.A., Huber-Sannwald, E., Malam Issa, O., Maestre, F., Reed, S., Rodriguez-Caballero, E., Tucker, C., Young, K., Zhang, Y., Zhao, Y., Zhou, X., Bowker, M., What is a biocrust? A refined, contemporary definition for a broadening research community. Biological Reviews 97, 1768–1785 (2022). 10.1111/brv.12862.

30. Kluge, M., A Fungus Eats a Cyanobacterium: The Story of the Geosiphon pyriformis Endocyanosis. Biology and Environment: Proceedings of the Royal Irish Academy *102B*, 11–14 (2002).

31. Krüger, M., Krüger, C., Wang, Y., Stajich, J.E., Keller, J., Chen, E.C., Yildirir, G., Villeneuve-Laroche, M., Roux, C., Delaux, P.M. and Corradi, N., The genome of Geosiphon pyriformis reveals ancestral traits linked to the emergence of the arbuscular mycorrhizal symbiosis. Current Biology, 31(7), pp.1570–1577 (2021). 10.1016/j.cub.2021.01.058.

32. Ebrahimi, H., Siavoshi, F., Heydari, S., Sarrafnejad, A., and Saniee, P., Yeast engineered translucent cell wall to provide its endosymbiont cyanobacteria with light. Arch Microbiol 202, 1317–1325 (2020). 10.1007/s00203-020-01835-w.

33. Bonfante, P., and Desirò, A., Who lives in a fungus? The diversity, origins and functions of fungal endobacteria living in Mucoromycota. ISME J 11, 1727–1735 (2017). 10.1038/ismej.2017.21.

34. Kelliher, J.M., Robinson, A.J., Longley, R., Johnson, L.Y.D., Hanson, B.T., Morales, D.P., Cailleau, G., Junier, P., Bonito, G., and Chain, P.S.G., The endohyphal microbiome: current progress and challenges for scaling down integrative multi-omic microbiome research. Microbiome 11, 192 (2023). 10.1186/s40168-023-01634-7.

35. Desirò, A., Salvioli, A., Ngonkeu, E.L., Mondo, S.J., Epis, S., Faccio, A., Kaech, A., Pawlowska, T.E., and Bonfante, P., Detection of a novel intracellular microbiome hosted in arbuscular mycorrhizal fungi. ISME J 8, 257–270 (2014). 10.1038/ismej.2013.151.

36. Torres-Cortés, G., Ghignone, S., Bonfante, P., and Schüßler, A. Mosaic genome of endobacteria in arbuscular mycorrhizal fungi: Transkingdom gene transfer in an ancient mycoplasma-fungus association. Proceedings of the National Academy of Sciences 112, 7785–7790 (2015). 10.1073/pnas.1501540112.

37. Naito, M., Morton, J.B., and Pawlowska, T.E. Minimal genomes of mycoplasma-related endobacteria are plastic and contain host-derived genes for sustained life within Glomeromycota. Proceedings of the National Academy of Sciences 112, 7791–7796 (2015). 10.1073/pnas.1501676112.

38. Sun, X., Chen, W., Ivanov, S., MacLean, A.M., Wight, H., Ramaraj, T., Mudge, J., Harrison, M.J., and Fei, Z. Genome and evolution of the arbuscular mycorrhizal fungus Diversispora epigaea (formerly Glomus versiforme) and its bacterial endosymbionts. New Phytologist 221, 1556–1573 (2019). 10.1111/nph.15472.

39. Robinson, A.J., House, G.L., Morales, D.P., Kelliher, J.M., Gallegos-Graves, L.V., LeBrun, E.S., Davenport, K.W., Palmieri, F., Lohberger, A., Bregnard, D., Estoppey, A., Buffi, M., Paul, C., Junier, T., Herve, V., Cailleau, G., Lupini, S., Nguyen, H., Zheng, A., Gimenes, L.J., Bindschedler, S., Rodrigues, D.F., Werner, J.H., Young, J.D., Junier, P., Chain, P.S.G., Widespread bacterial diversity within the bacteriome of fungi. Commun Biol 4, 1–13 (2021). 10.1038/s42003-021-02693-y.

40. Longley, R., Robinson, A., Liber, J.A., Bryson, A.E., Morales, D.P., LaButti, K., Riley, R., Mondo, S.J., Kuo, A., Yoshinaga, Y., Daum, C., Barry, K., Grigoriev, I., Desiro, A., Chain, P.S.G., Bonito, G., Comparative genomics of Mollicutes-related endobacteria supports a late invasion into Mucoromycota fungi. Commun Biol 6, 1–13 (2023). 10.1038/s42003-023-05299-8.

41. Izumi, H., Anderson, I.C., Alexander, I.J., Killham, K., and Moore, E.R.B. Endobacteria in some ectomycorrhiza of Scots pine (Pinus sylvestris). FEMS Microbiology Ecology 56, 34–43 (2006). 10.1111/j.1574-6941.2005.00048.x.

42. Arendt, K.R., Hockett, K.L., Araldi-Brondolo, S.J., Baltrus, D.A., and Arnold, A.E. Isolation of Endohyphal Bacteria from Foliar Ascomycota and In Vitro Establishment of Their Symbiotic Associations. Appl Environ Microbiol 82, 2943–2949 (2016). 10.1128/AEM.00452-16.

43. Desirò, A., Hao, Z., Liber, J.A., Benucci, G.M.N., Lowry, D., Roberson, R., and Bonito, G. Mycoplasma-related endobacteria within Mortierellomycotina fungi: diversity, distribution and functional insights into their lifestyle. The ISME Journal 12, 1743–1757 (2018). 10.1038/s41396-018-0053-9.

44. Lastovetsky, O.A., Ahn, E., Mondo, S.J., Toomer, K.H., Zhang, A., Johnson, L.M., and Pawlowska, T.E. Distribution and population structure of endobacteria in arbuscular mycorrhizal fungi at North Atlantic dunes. The ISME Journal 12, 3001–3013 (2018). 10.1038/s41396-018-0246-2.

45. Okrasińska, A., Bokus, A., Duk, K., Gęsiorska, A., Sokołowska, B., Miłobędzka, A., Wrzosek, M., and Pawłowska, J. New Endohyphal Relationships between Mucoromycota and Burkholderiaceae Representatives. Appl Environ Microbiol 87, e02707–20 (2021). 10.1128/AEM.02707-20.

46. Longley, R., Robinson, A.J., Asher, O.A., Middlebrook, E., Bonito, G., and Chain, P.S.G. Signatures of Mollicutes-related endobacteria in publicly available Mucoromycota genomes. mSphere 9, e00309–24 (2024). 10.1128/msphere.00309-24 .

47. Lastovetsky, O.A., Caruso, T., Brennan, F.P., Wall, D., Pylni, S., and Doyle, E. Spores of arbuscular mycorrhizal fungi host surprisingly diverse communities of endobacteria. New Phytologist 242, 1785–1797 (2024). 10.1111/nph.19605.

48. Partida-Martinez, L.P., and Hertweck, C. Pathogenic fungus harbours endosymbiotic bacteria for toxin production. Nature 437, 884–888 (2005). 10.1038/nature03997.

49. Mondo, S.J., Lastovetsky, O.A., Gaspar, M.L., Schwardt, N.H., Barber, C.C., Riley, R., Sun, H., Grigoriev, I.V., and Pawlowska, T.E. Bacterial endosymbionts influence host sexuality and reveal reproductive genes of early divergent fungi. Nat Commun 8, 1843 (2017). 10.1038/s41467-017-02052-8.

50. Büttner, H., Niehs, S.P., Vandelannoote, K., Cseresnyés, Z., Dose, B., Richter, I., Gerst, R., Figge, M.T., Stinear, T.P., Pidot, S.J., Hertweck, C., Bacterial endosymbionts protect beneficial soil fungus from nematode attack. Proceedings of the National Academy of Sciences 118, e2110669118 (2021). 10.1073/pnas.2110669118.

51. Vasil, I.K., and Giles, K.L. Induced Transfer of Higher Plant Chloroplasts into Fungal Protoplasts. Science 190, 680–680 (1975). 10.1126/science.127380.

52. O’connell, R.J., Bailey, J.A., and Richmond, D.V. A Chloroplast and Other Organelles of Phaseolusvulgaris Within a Hypha of Colletotrichumlindemuthianum. New Phytologist 96, 35–41 (1984). 10.1111/j.1469-8137.1984.tb03541.x.

53. Feng, J., Zhang, X., Wang, G., and Xie, S. Morphology and phylogenetic relationships of the chrysophytes associated with two mosses. Symbiosis 69, 151–159 (2016). 10.1007/s13199-016-0392-0.

54. Pent, M., Bahram, M., and Põldmaa, K. Fruitbody chemistry underlies the structure of endofungal bacterial communities across fungal guilds and phylogenetic groups. ISME J 14, 2131–2141 (2020). 10.1038/s41396-020-0674-7.

55. Huang, X., Yan, X., Tang, Y., and Yuan, X. Evaluating the Impact of *Trichoderma brevicompactum* 31636 on Root Rot of *Atractylodes macrocephala* and the Fungal Community in the Rhizosphere Soil. Clinical Complementary Medicine and Pharmacology 2, 100025 (2022). 10.1016/j.ccmp.2022.100025.

56. Kwon, J.-H., Ryu, J.-S., Chi, T.T.P., Shen, S.-S., and Choi, O. Soft Rot of Rhizopus oryzae as a Postharvest Pathogen of Banana Fruit in Korea. Mycobiology. (2012). 10.5941/MYCO.2012.40.3.214.

57. Rezacova, V.K.B. cz, and Kubatova, A.M.U. Saprobic microfungi in tea based on Camellia sinensis and on other dried herbs. Czech Mycology (Czech Republic) 57.

58. Mondo, S.J., Toomer, K.H., Morton, J.B., Lekberg, Y., and Pawlowska, T.E. Evolutionary Stability in a 400-Million-Year-Old Heritable Facultative Mutualism. Evolution 66, 2564– 2576 (2012). 10.1111/j.1558-5646.2012.01611.x.

59. Mondo, S.J., Salvioli, A., Bonfante, P., Morton, J.B., and Pawlowska, T.E. Nondegenerative Evolution in Ancient Heritable Bacterial Endosymbionts of Fungi. Mol Biol Evol 33, 2216–2231 (2016). 10.1093/molbev/msw086.

60. Amses, K., Desiró, A., Bryson, A., Grigoriev, I., Mondo, S., Lipzen, A., LaButti, K., Riley, R., Singan, V., Salazar-Hamm, P., King, J., Ballou, E., Pawlowska, T., Adeleke, R., Bonito, G., Uehling, J., Convergent reductive evolution and host adaptation in *Mycoavidus* bacterial endosymbionts of Mortierellaceae fungi. Fungal Genetics and Biology 169, 103838 (2023). 10.1016/j.fgb.2023.103838.

61. Goode, B.L., Eskin, J.A., and Wendland, B. Actin and Endocytosis in Budding Yeast. Genetics 199, 315–358 (2015). 10.1534/genetics.112.145540.

62. Commer, B., and Shaw, B.D. Current views on endocytosis in filamentous fungi. Mycology 12, 1–9 (2021). 10.1080/21501203.2020.1741471.

63. Bedsole, C.O., Vasselli, J.G., and Shaw, B.D. Endocytosis in filamentous Fungi: Coordinating polarized hyphal growth and membrane recycling. Fungal Genetics and Biology 179, 104000 (2025). 10.1016/j.fgb.2025.104000.

64. Tyson, R.H., and ap Rees, T. Starch synthesis by isolated amyloplasts from wheat endosperm. Planta 175, 33–38 (1988). 10.1007/BF00402879.

65. Neuhaus, H.E., and Emes, M.J. NONPHOTOSYNTHETIC METABOLISM IN PLASTIDS. Annual Review of Plant Biology 51, 111–140 (2000). 10.1146/annurev.arplant.51.1.111.

66. Giger, G.H., Ernst, C., Richter, I., Gassler, T., Field, C.M., Sintsova, A., Kiefer, P., Gäbelein, C.G., Guillaume–Gentil, O., Scherlach, K., Bortfeld-Miller, M., Zambelli, T., Sunagawa, S., Kunzler, M., Hertweck, C., Vorholt, J., Inducing novel endosymbioses by implanting bacteria in fungi. Nature 635, 415–422 (2024). 10.1038/s41586-024-08010-x.

67. Benoit, I., van den Esker, M.H., Patyshakuliyeva, A., Mattern, D.J., Blei, F., Zhou, M., Dijksterhuis, J., Brakhage, A.A., Kuipers, O.P., de Vries, R.P., Kovacs, A.T., Bacillus subtilis attachment to Aspergillus niger hyphae results in mutually altered metabolism. Environ Microbiol 17, 2099–2113 (2015). 10.1111/1462-2920.12564.

68. Kang, F., and Rawsthorne, S. Starch and fatty acid synthesis in plastids from developing embryos of oilseed rape (Brassica napus L.). The Plant Journal 6, 795–805 (1994). 10.1046/j.1365-313X.1994.6060795.x.

69. Sierra, J., Escobar-Tovar, L., and Leon, P. Plastids: diving into their diversity, their functions, and their role in plant development. Journal of Experimental Botany 74, 2508– 2526 (2023). 10.1093/jxb/erad044.

70. de Torres Zabala, M., Littlejohn, G., Jayaraman, S., Studholme, D., Bailey, T., Lawson, T., Tillich, M., Licht, D., Bölter, B., Delfino, L., Truman, W., Mansfield, J., Smirnoff, N., Grant, M., Chloroplasts play a central role in plant defence and are targeted by pathogen effectors. Nature Plants 1, 1–10 (2015). 10.1038/nplants.2015.74.

71. Tzelepis, G., Dölfors, F., Holmquist, L., and Dixelius, C. Plant mitochondria and chloroplasts are targeted by the *Rhizoctonia solani* RsCRP1 effector. Biochemical and Biophysical Research Communications 544, 86–90 (2021). 10.1016/j.bbrc.2021.01.019.

72. Fester, T., Strack, D., and Hause, B. Reorganization of tobacco root plastids during arbuscule development. Planta 213, 864–868 (2001). 10.1007/s004250100561.

73. Lohse, S., Schliemann, W., Ammer, C., Kopka, J., Strack, D., and Fester, T. Organization and Metabolism of Plastids and Mitochondria in Arbuscular Mycorrhizal Roots of Medicago truncatula. Plant Physiol 139, 329–340 (2005). 10.1104/pp.105.061457.

74. Strack, D., and Fester, T. Isoprenoid metabolism and plastid reorganization in arbuscular mycorrhizal roots. New Phytologist 172, 22–34 (2006). 10.1111/j.1469-8137.2006.01837.x.

75. Nielsen, B.L., Cupp, J.D., and Brammer, J. Mechanisms for maintenance, replication, and repair of the chloroplast genome in plants. J Exp Bot 61, 2535–2537. (2010). 10.1093/jxb/erq163.

76. Kunnimalaiyaan, M., and Nielsen, B.L. Chloroplast DNA Replication : Mechanism, Enzymes and Replication Origins. J. Plant Biochem. Biotechnol. 6, 1–7 (1997). 10.1007/BF03263000.

77. Christa, G. Kleptoplasty. Current Biology 33, R465–R467 (2023). 10.1016/j.cub.2023.03.036.

78. Van Steenkiste, N.W.L., Stephenson, I., Herranz, M., Husnik, F., Keeling, P.J., and Leander, B.S. A new case of kleptoplasty in animals: Marine flatworms steal functional plastids from diatoms. Science Advances 5, eaaw4337 (2019). 10.1126/sciadv.aaw4337.

79. Jesus, B., Jauffrais, T., Trampe, E.C.L., Goessling, J.W., Lekieffre, C., Meibom, A., Kühl, M., and Geslin, E. Kleptoplast distribution, photosynthetic efficiency and sequestration mechanisms in intertidal benthic foraminifera. ISME J 16, 822–832 (2022). 10.1038/s41396-021-01128-0.

80. Cruz, S., and Cartaxana, P. Kleptoplasty: Getting away with stolen chloroplasts. PLOS Biology 20, e3001857 (2022). 10.1371/journal.pbio.3001857.

81. Nishitani, G., Nagai, S., Hayakawa, S., Kosaka, Y., Sakurada, K., Kamiyama, T., and Gojobori, T. Multiple Plastids Collected by the Dinoflagellate Dinophysis mitra through Kleptoplastidy. Applied and Environmental Microbiology 78, 813–821 (2012). 10.1128/AEM.06544-11.

82. Cevasco, M.E., Lechliter, S.M., Mosier, A.E., and Perez, J. Initial Observations of Kleptoplasty in the Foraminifera of Coastal South Carolina. sena 14, 361–372 (2015). 10.1656/058.014.0216.

83. Pinko, D., Langlet, D., Sur, O., Husnik, F., Holzmann, M., Rubin-Blum, M., Rahav, E., Belkin, N., Kucera, M., Morard, R., Abdu, U., Upcher, A., Abramovich, S., Long-term functional kleptoplasty in benthic foraminifera. iScience 28 (2025). 10.1016/j.isci.2025.112028.

84. Green, B.J., Li, W.-Y., Manhart, J.R., Fox, T.C., Summer, E.J., Kennedy, R.A., Pierce, S.K., and Rumpho, M.E. Mollusc-Algal Chloroplast Endosymbiosis. Photosynthesis, Thylakoid Protein Maintenance, and Chloroplast Gene Expression Continue for Many Months in the Absence of the Algal Nucleus1. Plant Physiol 124, 331–342 (2000). 10.1104/pp.124.1.331.

85. Cartaxana, P., Morelli, L., Cassin, E., Havurinne, V., Cabral, M., and Cruz, S. Prey species and abundance affect growth and photosynthetic performance of the polyphagous sea slug Elysia crispata. Royal Society Open Science 10, 230810 (2023). 10.1098/rsos.230810.

86. Pelletreau, K.N., Worful, J.M., Sarver, K.E., and Rumpho, M.E. Laboratory culturing of Elysia chlorotica reveals a shift from transient to permanent kleptoplasty. Symbiosis 58, 221–232 (2012). 10.1007/s13199-012-0192-0.

87. Pelletreau, K.N., Weber, A.P.M., Weber, K.L., and Rumpho, M.E. Lipid Accumulation during the Establishment of Kleptoplasty in Elysia chlorotica. PLOS ONE 9, e97477 (2014). 10.1371/journal.pone.0097477.

88. Cartaxana, P., Trampe, E., Kühl, M., and Cruz, S. Kleptoplast photosynthesis is nutritionally relevant in the sea slug Elysia viridis. Sci Rep 7, 7714 (2017). 10.1038/s41598-017-08002-0.

89. Pierce, S.K., Curtis, N.E., and Middlebrooks, M.L. Sacoglossan sea slugs make routine use of photosynthesis by a variety of species-specific adaptations. Invertebrate Biology 134, 103–115 (2015). 10.1111/ivb.12082.

90. Mendoza, M., Rocha, S., Troncoso, J., Posada, D., and Canchaya, C. Transcriptomic landscape of the kleptoplastic sea slug Elysia viridis. J Molluscan Stud 89, eyad001 (2023). 10.1093/mollus/eyad001.

91. Bolyen, E., Rideout, J.R., Dillon, M.R., Bokulich, N.A., Abnet, C.C., Al-Ghalith, G.A., Alexander, H., Alm, E.J., Arumugam, M., Asnicar, F., et al. Reproducible, interactive, scalable and extensible microbiome data science using QIIME 2. Nat Biotechnol 37, 852– 857 (2019). 10.1038/s41587-019-0209-9.

92. Callahan, B.J., McMurdie, P.J., Rosen, M.J., Han, A.W., Johnson, A.J.A., and Holmes, S.P. DADA2: High-resolution sample inference from Illumina amplicon data. Nat Methods 13, 581–583 (2016). 10.1038/nmeth.3869.

93. Rognes, T., Flouri, T., Nichols, B., Quince, C., and Mahé, F. VSEARCH: a versatile open source tool for metagenomics. PeerJ 4, e2584 (2016). 10.7717/peerj.2584.

94. Edgar, R.C. MUSCLE: multiple sequence alignment with high accuracy and high throughput. Nucleic Acids Res 32, 1792–1797 (2004). 10.1093/nar/gkh340.

95. Moore, K.R., Magnabosco, C., Momper, L., Gold, D.A., Bosak, T., and Fournier, G.P. An Expanded Ribosomal Phylogeny of Cyanobacteria Supports a Deep Placement of Plastids. Front. Microbiol. 10 (2019). 10.3389/fmicb.2019.01612.

96. Stamatakis, A. RAxML version 8: a tool for phylogenetic analysis and post-analysis of large phylogenies. Bioinformatics 30, 1312–1313 (2014). 10.1093/bioinformatics/btu033.

97. Choi, H. M., Beck, V. A., & Pierce, N. A. Next-generation in situ hybridization chain reaction: higher gain, lower cost, greater durability. ACS nano, 8(5), 4284–4294 (2014).

98. Amann, R.I., Binder, B.J., Olson, R.J., Chisholm, S.W., Devereux, R., and Stahl, D.A. Combination of 16S rRNA-targeted oligonucleotide probes with flow cytometry for analyzing mixed microbial populations. Applied and Environmental Microbiology 56, 1919–1925 (1990). 10.1128/aem.56.6.1919-1925.1990.

99. Hardwick, S.A., Chen, W.Y., Wong, T., Kanakamedala, B.S., Deveson, I.W., Ongley, S.E., Santini, N.S., Marcellin, E., Smith, M.A., Nielsen, L.K., Lovelock, C., Neilan, B., Mercer, T., Synthetic microbe communities provide internal reference standards for metagenome sequencing and analysis. Nat Commun 9, 3096 (2018). 10.1038/s41467-018-05555-0.

100. Li, P.-E., Lo, C.-C., Anderson, J.J., Davenport, K.W., Bishop-Lilly, K.A., Xu, Y., Ahmed, S., Feng, S., Mokashi, V.P., and Chain, P.S.G. Enabling the democratization of the genomics revolution with a fully integrated web-based bioinformatics platform. Nucleic Acids Research 45, 67–80 (2017). 10.1093/nar/gkw1027.

101. Li, H. Minimap2: pairwise alignment for nucleotide sequences. Bioinformatics 34, 3094– 3100 (2018). 10.1093/bioinformatics/bty191.

102. Li, H. New strategies to improve minimap2 alignment accuracy. Bioinformatics 37, 4572– 4574 (2021). 10.1093/bioinformatics/btab705.

103. Jin, J.-J., Yu, W.-B., Yang, J.-B., Song, Y., dePamphilis, C.W., Yi, T.-S., and Li, D.-Z. GetOrganelle: a fast and versatile toolkit for accurate de novo assembly of organelle genomes. Genome Biology 21, 241 (2020). 10.1186/s13059-020-02154-5.

104. Robinson, A.J., Daligault, H.E., Kelliher, J.M., LeBrun, E.S., and Chain, P.S.G. Multiple Cases of Bacterial Sequence Erroneously Incorporated Into Publicly Available Chloroplast Genomes. Front Genet 12, 821715 (2021). 10.3389/fgene.2021.821715.

105. Nguyen, N.H., Song, Z., Bates, S.T., Branco, S., Tedersoo, L., Menke, J., Schilling, J.S., and Kennedy, P.G. FUNGuild: An open annotation tool for parsing fungal community datasets by ecological guild. Fungal Ecology 20, 241–248 (2016). 10.1016/j.funeco.2015.06.006.

106. Wickham, H. ggplot2. WIREs Computational Statistics 3, 180–185 (2011). 10.1002/wics.147.

107. 107. Wickham, H. ggplot2 (Springer International Publishing) (2016). 10.1007/978-3-319-24277-4.

108. Racine, J.S. Rstudio: A Platform-Independent Ide for R and Sweave. Journal of Applied Econometrics 27, 167–172 (2012).

