## Supplemental Materials for "Phylogenetically diverse fungi harbor plant- and algal-derived plastids"

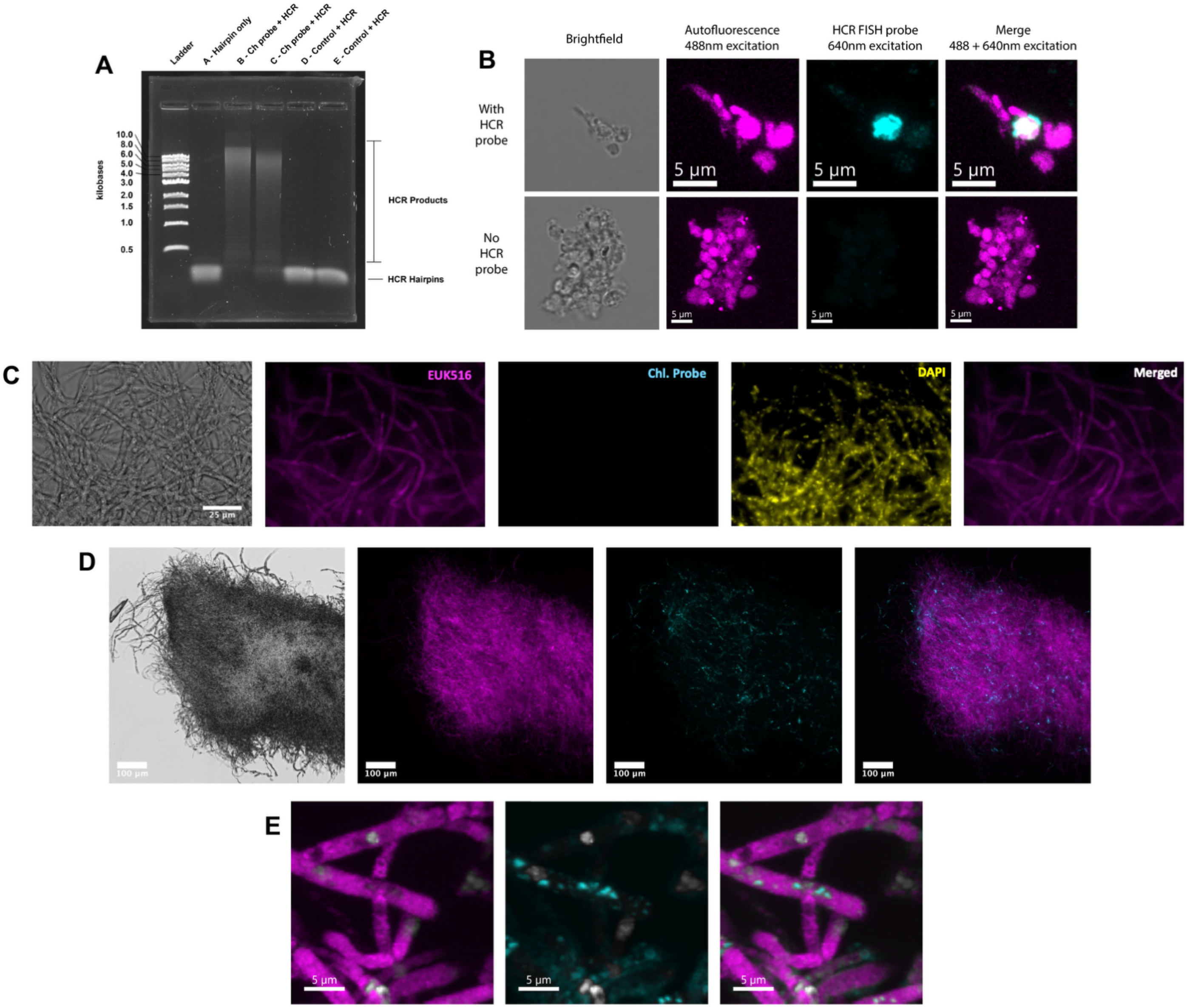



**Fig. S1. HCR-FISH controls, validations, and confirmations of endohyphal chloroplast 16S rRNA gene sequences within *Mortierella* and *Trichoderma* fungal isolates. A**) Agarose gel electrophoresis results of *in vitro* HCR amplification of the chloroplast probe. Lanes include the ladder; the hairpin-only control which contains only the HCR metastable hairpins without the initiator sequence; chloroplast HCR probe with initiator sequence pre-hybridized to hairpin 1 prior to addition of hairpin 2 and amplification; chloroplast probe with initiator sequence pre-hybridized to hairpin 2 prior to addition of hairpin 1 and amplification; non-specific primer sequence without initiator sequence pre-hybridized to hairpin 1 prior to addition of hairpin 2 and amplification; non-specific primer sequence without initiator sequence pre-hybridized to hairpin 2 prior to addition of hairpin 1 and amplification. **B**) Validation of HCR probe with isolated *Musa* chloroplasts. **From left to right**: Brightfield, chloroplast autofluorescence (488nm excitation), HCR-FISH probe (640nm excitation), merged autofluorescence and HCR-FISH probe fluorescence signatures. **C**) Control images of a fungal isolate (LANL.1351.123;

*Mortierella* sp.) with no chloroplast 16S rRNA gene sequences detected in the amplicon screen. HCR probe was added, but no fluorescence was detected. From left to right: brightfield, 18S rRNA gene (EUK516), chloroplast HCR-FISH probe, DAPI, merged image of the EUK516 and the chloroplast HCR FISH probe. **D**) View of a large portion of *Mortierella alpina* (LANL.1351.60) mycelia. Images were taken ~6 months after the images shown in Figure 2. **E**) LANL.1351.13 *Trichoderma* sp. isolate stained with the same chloroplast HCR-FISH probe. Left to right: 18S rRNA gene (EUK516; magenta) + DAPI (white), chloroplast HCR-FISH probe (turquoise) + DAPI (white), merge of EUK516 (magenta), chloroplast HCR-FISH probe (turquoise), and DAPI. (HCR-FISH, hybridization chain reaction-fluorescence *in situ* hybridization; DAPI, 4′,6-diamidino-2-phenylindole).

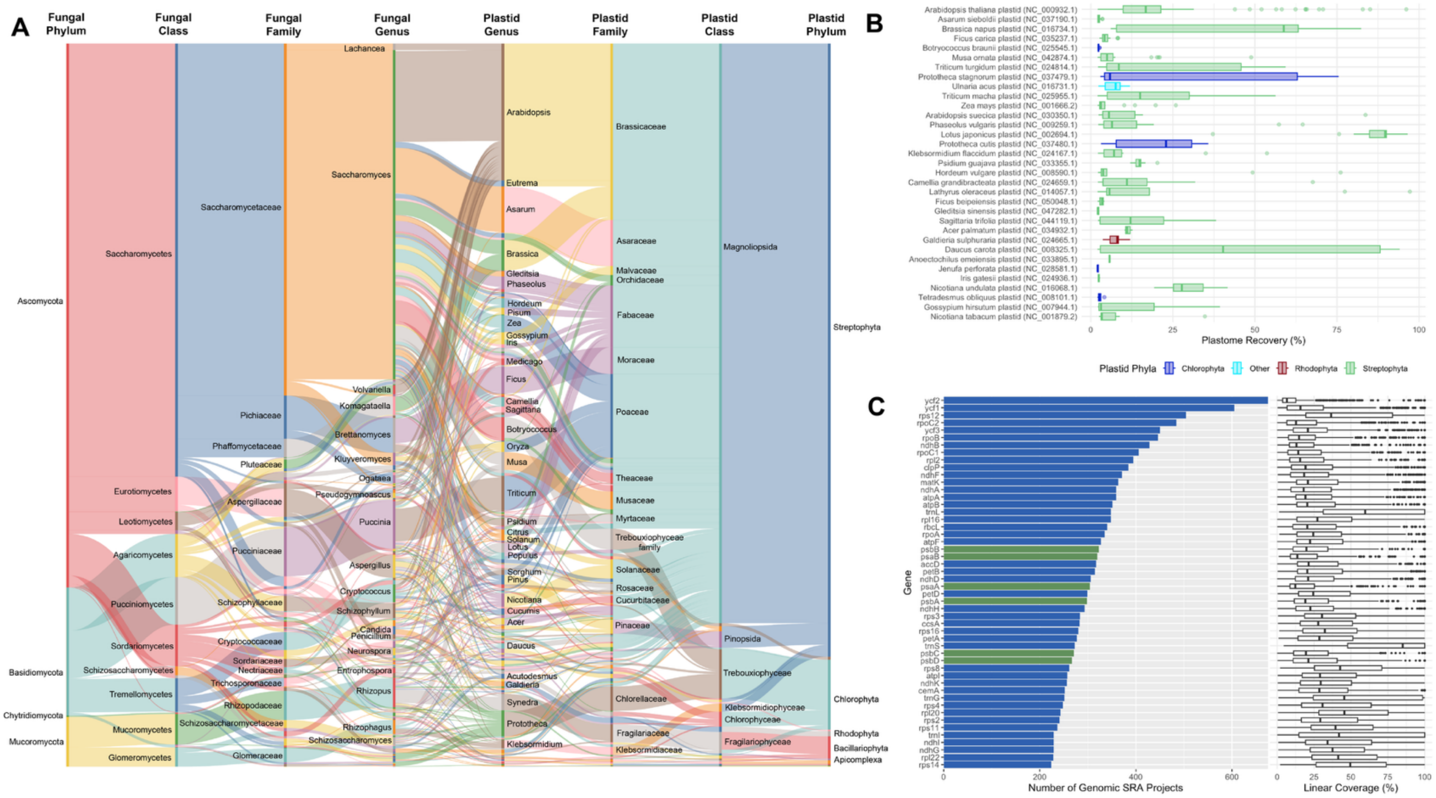


**Fig. S2. Relationship between fungal and chloroplast taxonomy identified from the SRA screen and subsets of their recovered plastome gene content or expressed transcripts. A)** Sankey diagram depicting the identified relationships between screened fungal taxa (left side) and associated plastid host taxonomy (right side). **B)** Box and whisker plot showing the plastome recovery (%) of chloroplast references that were detected in at least 5 unique fungal sequencing datasets (n=33). Bars are color coded based on plastid phyla. **C)** Top 50 genes recovered from genomic fungal SRA runs (by number of SRA runs that identified that gene); n=705 of total genomic fungal SRA runs within the filtered dataset of ≥2% plastome coverage. Green denotes photosystem genes. Box plot on the right displays the linear coverage (%) of the corresponding gene for each SRA in the filtered dataset where that gene was identified.

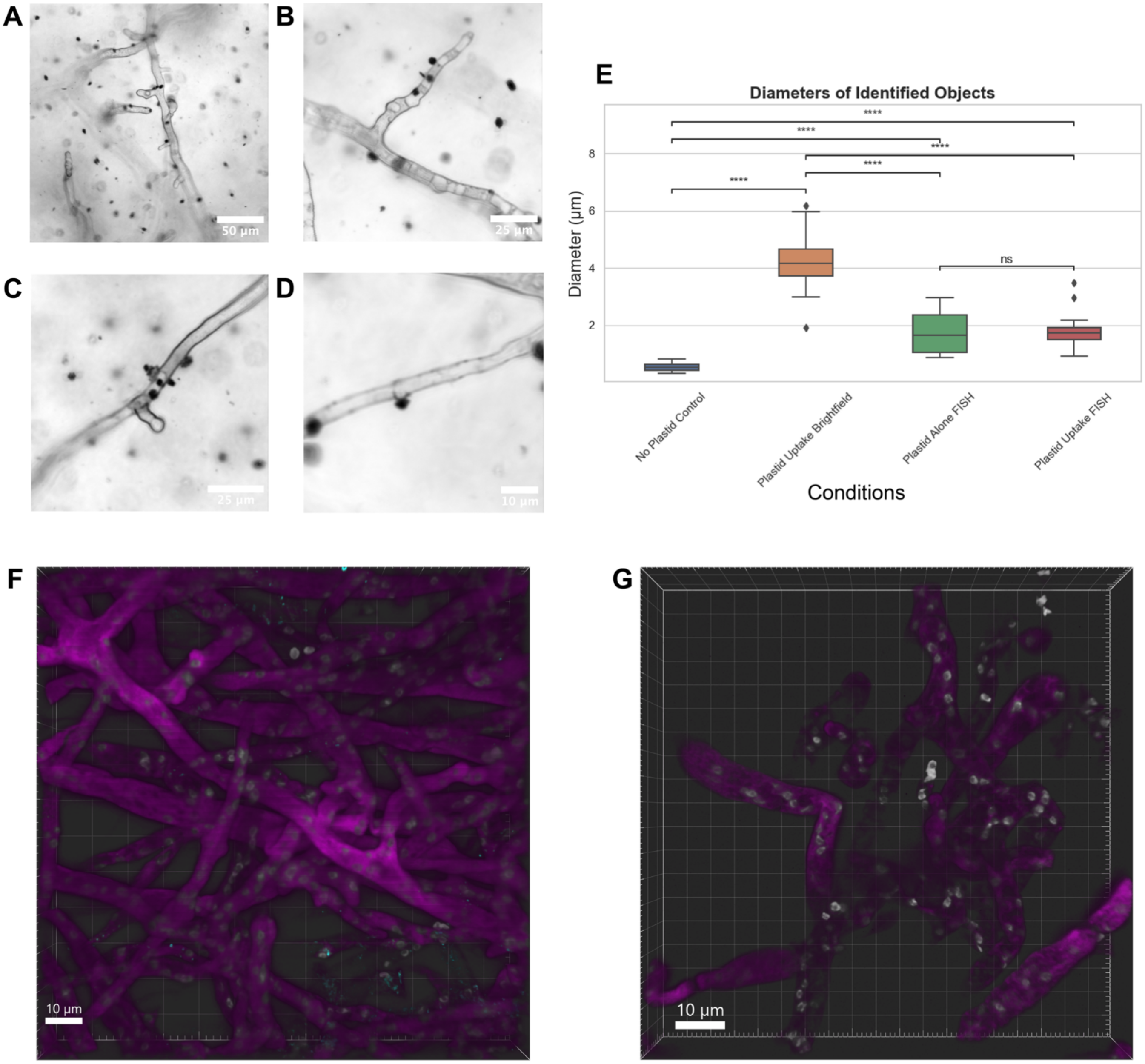


**Fig. S3. HCR-FISH controls and additional brightfield images provide additional support for the observed results of the chloroplast internalization experiment. A-D)** Brightfield images taken throughout the course of the internalization experiment. *Rhizopus* sp. hyphae are visible along with isolated *Musa* sp. chloroplasts (black circles). Panel A contains an example of an interaction between a hyphal tip and a chloroplast. Panel D shows an interaction between a fungal branch point and an adhered chloroplast. **E)** Quantification of turquoise dot size for the Rhizopus BP13a no plastid control (no chloroplasts were added; Figure S3F) compared to the chloroplasts in the brightfield images (Figure 5 and S3A-D; labeled as “Plastid Uptake Brightfield”), the chloroplast-alone HCR FISH control images (Figure S1B; labeled as “Plastid Alone FISH”), and the HCR FISH images of the Rhizopus BP13a with chloroplasts added (Figure 6; labeled as “Plastid Uptake FISH”). Y-axis is dot size in micrometers. Each condition included $n=35$ across 4 unique images. Four asterisks indicate $p<0.0001$. **F)** Image from the

*Rhizopus* BP13a negative control (no chloroplasts were added); DAPI (fungal nuclei): white; fungal 18S rRNA gene (EUK516): magenta. **G)** HCR control sample: HCR hairpin probes were added to a *Rhizopus* sp. sample in the absence of the chloroplast hybridization sequence with the initiator. DAPI (fungal nuclei): white; fungal 18S rRNA gene (EUK516): magenta. (HCR-FISH, hybridization chain reaction-fluorescence *in situ* hybridization; DAPI, 4’,6-diamidino-2-phenylindole).

**Table S9.**
The effect of the chloroplast enrichment probes on the spike-in control samples and the three fungal isolates and associated plastomes.

| | | Enriched | | | Unenriched | | |
| --- | --- | --- | --- | --- | --- | --- | --- |
| **Sample** | **Chloroplast concentration from spike-in or extrapolated concentration from enriched regression (ng/μL)** | **Reads mapped (#)** | **Plastome Reads Mapped (%)** | **Plastome Coverage (%)** | **Reads mapped (#)** | **Plastome Reads Mapped (%)** | **Plastome Coverage (%)** |
| Spike-in 1 | 0.057 | 87210 | 6.51 | 99.1333 | 383 | 0.01 | 17.397 |
| Spike-in 2 | 0.0057 | 12611 | 0.908 | 82.9054 | 85 | 0.005 | 1.1527 |
| Spike-in 3 | 0.00057 | 1239 | 0.107 | 12.5109 | 76 | 0.005 | 0.0793 |
| Spike-in 4 | 0.000057 | 1432 | 0.114 | 3.1028 | 27 | 0.004 | 0.2684 |
| BP16B | 0.00458854 | 8502 | 0.65 | 60.7881 | 18 | 0.00071284 | 1.2508 |
| LANL.1351.99 | 0.0108809 | 16724 | 1.355 | 36.0695 | 111 | 0.0098514 | 0.0616 |
| LANL.1351.40 | 0.0266878 | 36131 | 3.126 | 95.1855 | 53 | 0.00293954 | 4.6384 |

**Table S1. (separate file)**
Amplicon Sequence Variant (ASV) table depicting the presence of putative chloroplast sequences in diverse fungal isolates across multiple culture collections.

**Table S2. (separate file)**
BLASTn results of the putative chloroplast ASVs used to filter out lower confidence ASVs prior to OTU groupings.

**Table S3. (separate file)**
VSEARCH results of the groupings of the chloroplast ASVs into 38 OTUs and the OTU taxonomic assignments show high levels of similarity to chloroplast references.

**Table S4. (separate file)**
OTU table depicting the fungal isolates from the culture collections with chloroplast OTUs present - read counts were concatenated from the ASVs that were grouped into the OTUs.

**Table S5. (separate file)**
The ITS sequences and taxonomic assignments of the fungal isolates derived from *Musa* sp. rhizospheres or *Bouteloua gracilis* roots.

**Table S6. (separate file)**
Amplicon Sequence Variant (ASV) table depicting the presence of chloroplast ASVs associated with diverse fungi freshly isolated from plant-associated environments.

**Table S7. (separate file)**
OTU table of the grouped chloroplast ASVs and their associated fungal hosts freshly isolated from plant-associated environments.

**Table S8. (separate file)**
Chloroplast enrichment probes designed from the NCBI RefSeq organelle genome data package.

**Table S10. (separate file)**
**The results of the NCBI SRA screen of fungal sequencing runs for chloroplast signatures.** *Full Screen Sheet*) The total unfiltered list of the fungal sequencing SRA accessions that were screened and what initially contained putative chloroplast reads; also includes the results of the metadata screen; *Filtered SRA Dataset Sheet*) The filtered dataset of SRA runs that passed our metadata screen and had at least 2% plastome coverage; *Excluded References Sheet*) The chloroplast references that were excluded from our final analyses and results.

**Table S11. (separate file)**
A FunGuild database search reveals functional and trophic mode diversity from the fungal genera identified through the screen of NCBI SRA runs.

**Movie S1.**

3D video projection of the image shown in Figure 2B and 2C depicts endohyphal plastids within *Mortierella alpina* (LANL.1351.60) mycelium.

**Movie S2.**

3D video projection of the image shown in Figure 6A depicts endohyphal chloroplasts.
